# The Role of ATP and Ion Activity in the Emergence of Epileptiform Activity

**DOI:** 10.64898/2026.12.23.776382

**Authors:** Guillaume Girier, Piotr Suffczynski, Ko Matsui, Jan Kudláček, Anna Svobodová, Přemysl Jiruška, Jaroslav Hlinka, Helmut Schmidt

## Abstract

Epilepsy is characterized by spontaneous episodes of excessive neuronal activity that can take different forms, including brief recurrent seizures, prolonged seizure states, and sustained depolarization. What determines which of these states emerges remains unclear. Here, we used computational simulations to examine how ATP-dependent Na+/K+-ATPase activity and astrocytic potassium buffering contribute to these state transitions. The simulations were constrained using previously published electrophysiological recordings and neuronal ATP-sensitive fluorescence measurements. Reducing ATP production prolonged seizure-like activity, whereas reducing astrocytic potassium clearance promoted extracellular potassium accumulation and ultimately drove the system into a sustained depolarized state. Changes in neuronal excitability further influenced whether seizure-like activity emerged under near-physiological extracellular potassium conditions. These results suggest that metabolic limitation, potassium-clearance failure, and neuronal excitability make distinct contributions to transitions between epileptic states.

**Significance statement:** Epileptic activity can take qualitatively different forms, ranging from brief recurrent seizures to prolonged seizure states and sustained depolarization, but the mechanisms determining transitions among these states remain unclear. Using a computational model constrained by previously published electrophysiological recordings and neuronal ATP-sensitive fluorescence measurements, we examined how energy availability and potassium homeostasis shape these transitions. Reducing ATP production prolonged seizure-like activity, whereas impaired astrocytic potassium clearance promoted extracellular potassium accumulation and ultimately drove the system toward sustained depolarization. Neuronal excitability further influenced whether seizure-like activity emerged under near-physiological extracellular potassium conditions. These results provide a simple mechanistic framework in which energy limitation, potassium-clearance failure, and neuronal excitability make distinct contributions to different forms of epileptic activity.

## Introduction

Epilepsy is characterized by recurrent episodes of excessive neuronal activity that can evolve into qualitatively different dynamical states, including brief recurrent seizures, prolonged seizure activity, and sustained depolarization associated with spreading depression. Although these states are well recognized experimentally, it remains unclear which physiological mechanisms determine the state that emerges and how transitions between these states occur [1–6].

A large body of work has shown that ion concentration dynamics, and in particular extracellular potassium regulation, play a fundamental role in these state transitions [7–9]. Activity-dependent accumulation of potassium increases neuronal excitability and can trigger seizure onset, while its clearance is essential for terminating seizures and restoring baseline conditions [10–14]. Models incorporating ion homeostasis have demonstrated that slow ion variables can act as bifurcation parameters, driving transitions between interictal, ictal, and depolarized states [14–20]. In this context, astrocytic potassium buffering has emerged as a key regulatory mechanism controlling whether neuronal activity remains stable or evolves toward pathological regimes [21].

Alongside ion mechanisms, metabolic processes are also believed to strongly influence seizure dynamics [22–25]. The Na^+^/K^+^-ATPase (NKA), which is essential for maintaining ion gradients, directly depends on intracellular ATP availability. As a result, metabolic state is expected to modulate neuronal excitability by constraining the ability of neurons and glia to restore ion homeostasis after periods of intense activity. Oxygen supply as a proxy for energetic constraints [26–28], as well as ATP dynamics [28] have been explored at the spiking neuron level, demonstrating their role in seizures [26–28] and spreading depression [26, 27] computationally. Nevertheless, computationally efficient models for large-scale neuronal networks incorporating these mechanisms are still lacking. In parallel, experimental and theoretical studies consistently highlight important roles for both potassium dynamics and energy metabolism in shaping seizure initiation, maintenance, and termination [7, 11, 23].

New experimental observations provide a better understanding of ATP levels decreasing during epileptic events [29], which helps to further constrain computational models. Although fluorescence-based measurements of ATP-related signals remain indirect and difficult to interpret quantitatively, they reveal robust and reproducible qualitative trends—such as the time scales and relative magnitude of ATP depletion and recovery—which provide valuable constraints for calibrating the dynamics of computational models, even in the absence of precise absolute values. The goal of this work was to clarify the joint role of ATP-dependent pump activity and astrocytic potassium buffering in shaping epileptic state transitions. We extend the Epileptor-2 framework to include several biologically motivated modifications. First, we introduce a non-monotonic firing rate function that captures depolarization block, alongside revised potassium efflux and sodium influx equations. Second, we explicitly account for the influence of the Na-K pump current on the membrane potential. Third, we explicitly incorporate intracellular ATP dynamics controlling NKA efficacy, together with glial potassium uptake mechanisms. This allows us to investigate how metabolic limitations and ion clearance interact to determine whether the system evolves toward recurrent seizure-like events (SLEs), prolonged seizure states known as status epilepticus-like events (SELEs), or depolarized regimes resembling spreading depression-like events (SDLEs).

In this study, we asked how ATP-dependent NKA activity and astrocytic potassium buffering, two major homeostatic mechanisms, differentially influence transitions among these pathological states. We incorporated these mechanisms into a computational model and constrained its behavior using previously published electrophysiological recordings and neuronal ATP-sensitive fluorescence measurements. We then systematically varied ATP production and glial potassium uptake to determine how metabolic capacity and potassium clearance shape seizure duration and transitions toward sustained depolarization. Finally, we examined how neuronal excitability modifies these transitions, including whether seizure-like activity can emerge under near-physiological extracellular potassium conditions. This approach allowed us to distinguish the contributions of energy limitation, potassium-clearance failure, and intrinsic excitability to different forms of epileptic dynamics.

## Materials and Methods

### Extended Epileptor-2

In this study, we develop a modified version of the Epileptor-2 model based on earlier work [30, 31]. Our modifications include: (i) an explicit contribution of the pump current *I*_pump_ to the membrane potential *V* (see Supplementary Material Electrogenic contribution of *I*_pump_ to membrane voltage); (ii) a glial contribution to the regulation of the extracellular potassium concentration; (iii) new equations for the firing rate, potassium efflux, and sodium influx; and (iv) a noise term in the voltage equation.

We chose a modified version of the Epileptor-2 model [30, 31]:

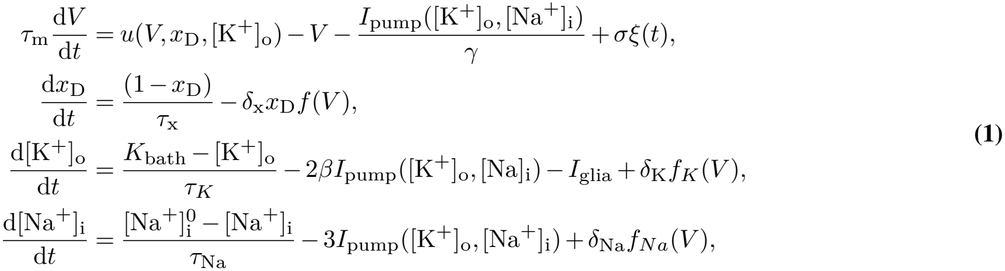

where *V* is the average membrane potential of pyramidal cells, *x*_D_ is the synaptic resource, and [K^+^]_o_ and [Na^+^]_i_ are the extracellular potassium and intracellular sodium concentrations, respectively. When noise is added, it is implemented as white noise with 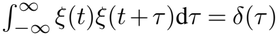, and standard deviation *σ* = 600 mVs^*−*1*/*2^.

The membrane potential *V* is driven by the potassium concentration [K^+^]_o_ and synaptic input, which is concisely expressed by

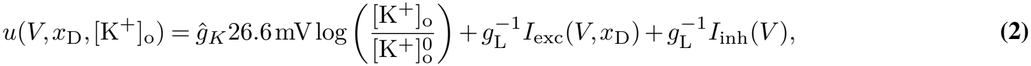

where the first term is the potassium depolarizing current (with *ĝ*_*K*_ = *g*_*K*_*/g*_L_ being the relative potassium conductance), and *I*_*exc*_ and *I*_*inh*_ are the excitatory and inhibitory synaptic inputs to the excitatory population. The excitatory synaptic input *I*_*exc*_ is defined as:

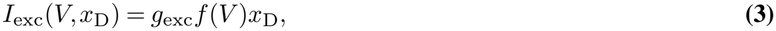

with *g*_*exc*_ being the conductance of excitatory synapses, and *f* (*V*) being the firing rate of the excitatory population. We note here that the excitatory synaptic input is current-based, since the reversal potential for excitatory synapses is so large that its difference from the membrane potential can be considered roughly constant [32]. The inhibitory synaptic input *I*_*inh*_ is defined as [33]:

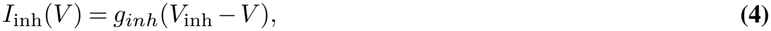

with *g*_*inh*_ being the conductance of inhibitory synapses, considered constant and positive due to the persistent activity of an inhibitory neuronal population, and *V*_inh_ their reversal potential. The activity of the Na-K pump is computed as follows [34]:

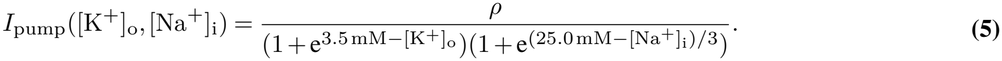

with *ρ* being the pump strength.

Glial cells contribute to the regulation of extracellular potassium concentration through a buffering mechanism that increases with potassium levels. This process is modeled as a saturating function of the extracellular potassium concentration, reflecting the progressive activation of potassium uptake by glial cells at elevated potassium levels:

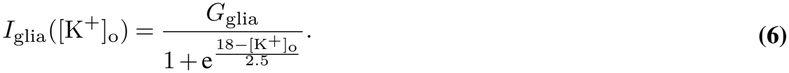

where *G*_glia_ denotes the maximal strength of glial potassium uptake and [K^+^]_o_ is the extracellular potassium concentration (in mM). This sigmoidal function describes the activation of glial potassium buffering as extracellular potassium increases, with a half-activation concentration of 18 mM and a slope factor of 2.5 mM [27].

### Firing rate, potassium efflux and sodium influx

To motivate our choice of modifying the equations for the firing rate and potassium efflux and sodium influx, we compared the extended Epileptor-2 with a single-neuron biological model, namely the Hodgkin-Huxley (HH) model [35]. The equations are defined in Supplementary Material Hodgkin-Huxley model.

In Fig. 1.A-C, we show the firing rate, potassium outward current and sodium inward current of the HH model.

**Fig. 1.**
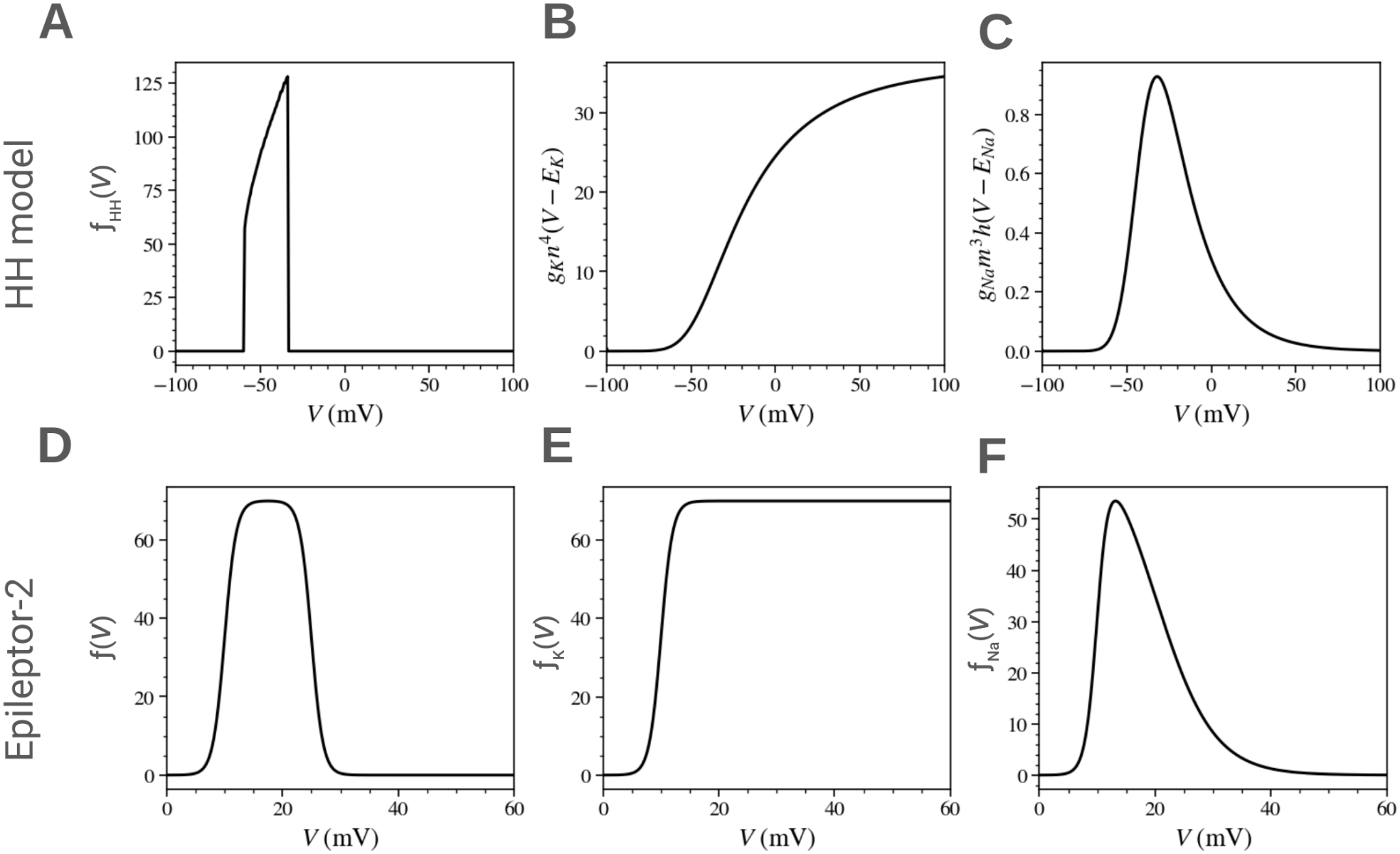
Firing rate function, activity-dependent potassium and activity-dependent sodium equation with respect to membrane potential input of (A-C) Hodgkin-Huxley and of (D-F) the extended Epileptor-2 model. The HH model parameters are defined in Supplementary Material Hodgkin-Huxley model, and the extended Epileptor-2 model function parameters are listed in Tab. 1.

To obtain Fig. 1.A, we first apply a Voltage-Clamp (VC) protocol to the V-equation: We define a VC current 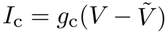, where 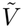 is a control variable representing the target membrane potential imposed by the voltage-clamp protocol, whose temporal evolution follows a slow linear ramp 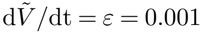. The coupling conductance *g*_c_ determines the strength with which the actual membrane potential *V* is driven toward the command potential 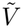. For Fig. 1.A-C, *g*_c_ equals to −4.

By starting the slow VC process at a low membrane potential stable state (that is to say the resting state), such a protocol makes the model stabilize and follow the stable branch of steady states. Then, because the increase of 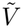 is slow, the protocol allows also to follow closely the unstable branches without being repelled [36]. Since the model stabilizes, this VC protocol allows then to obtain the current of the model 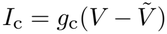, based on the control variable 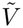. Then, by injecting *I*_c_ to the HH model, we can study the membrane potential dynamic, and computing the spike frequency of the model, *f*_HH_. In Fig. 1.B-C, we plot *g*_K_*n*^4^(*V− E*_K_) as the HH potassium outward current and *g*_Na_*m*^3^*h*(*V −E*_Na_) as the sodium inward current which can be found in the V-equation (Eq. (14))

In Fig. 1.A shows the results for an excitability class II neuron, that is to say that the firing rate *f*_HH_ is non-continuous at the transition from resting state to firing state. When the neuron starts to fire as V increases, the firing rate increase, and then drop to 0 because of the depolarization block. In the original Epileptor-2, this dynamic was not present, and we decided to add it for more realism. Moreover, for the extended Epileptor-2, the transitions between the resting, firing state and depolarization block are smoother, due to the fact that we assume the extended Epileptor-2 being a population of heterogeneous neurons having a spread in the distribution of the firing thresholds.

In Fig. 1.B-C, the potassium current rises and remains elevated as *V* increases, due to a lack of inactivation, whereas the sodium current first increases and then decreases to 0, due to inactivation process. Such behavior is referred to as depolarization block, observed at highly depolarized potentials [27, 37]

Following these biological concepts, we introduced a new firing rate function (Eq. (7)), potassium efflux (Eq. (8)) and sodium influx (Eq. (9)). The firing rate function *f* (*V*) is chosen to be a product of two sigmoid functions with maximum firing rate *f*_max_ (see Fig. 1 for the dependence of the function on membrane potential):

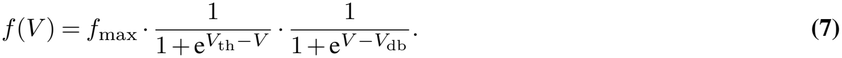

where *V*_th_ is the excitability threshold and *V*_db_ is the depolarization block threshold. Unlike a standard sigmoid, this function is non-monotonic: the firing rate first increases with *V* past *V*_th_, then decreases at high depolarization levels, capturing the phenomenon of depolarization block.

*f*_*K*_(*V*) and *f*_*Na*_(*V*) model respectively the potassium and sodium fluxes associated with neuronal firing:

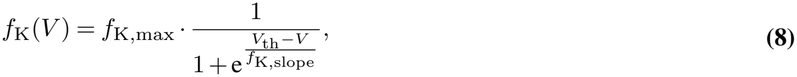

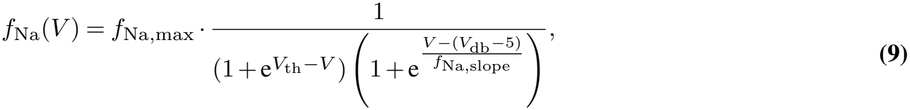

where *f*_K,max_ and *f*_Na,max_ are the maximal potassium efflux and sodium influx rates, respectively.

The function *f*_K_(*V*) represents the potassium efflux due to neuronal activity, whereas *f*_Na_(*V*) captures the sodium influx during firing as well as its reduction at highly depolarized potentials.

The dynamics of the new firing rate function (Eq. (7)), potassium efflux (Eq. (8)), and sodium influx (Eq. (9)) can be found in subplots D, E, and F of Fig. 1, respectively.

### ATP dynamics

In order to modulate the activity of the sodium-potassium pumps, we introduce a dynamic formulation for the pump flux, *ρ*. Because each cycle of the Na-K ATPase consumes ATP during the translocation of Na^+^ and K^+^ ions across the membrane, the availability of ATP directly constrains pump efficacy [38, 39]. To capture this bioenergetic coupling, we define *ρ* as an ATP-dependent variable governed by a Michaelis-Menten or Hill-type relationship [40, 41], reflecting a classical ligand-receptor interaction between ATP and the pump. This formulation allows the pump activity to adapt naturally to metabolic state and ensures that ion homeostasis emerges from energetically grounded dynamics:

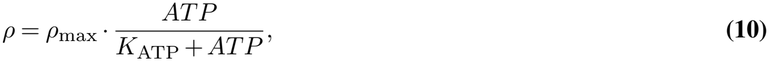

where *ρ*_max_ represents the maximum flux that *ρ* can reach and *K*_ATP_ is the half-saturation constant. We describe the intracellular ATP concentration dynamics as:

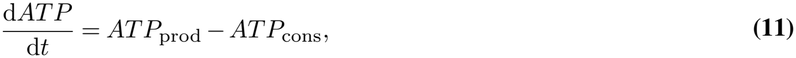

where *ATP*_prod_ and *ATP*_cons_ are respectively the production and consumption rate of ATP. The production rate of ATP is defined as:

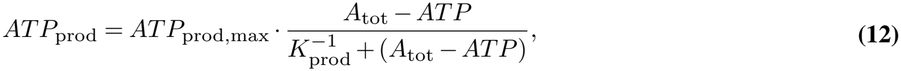

where *ATP*_prod,max_ is the maximal ATP production rate, *A*_tot_ minus ATP represents the available ADP pool driving production, and *K*_prod_ is the inverse of the half-saturation constant governing this dependence. *K*_prod_ is chosen as the inverse of the half saturation constant to make it directly comparable with *ATP*_prod,max_ (see Fig. 5). *ATP*_prod,max_ and *K*_prod_ can be interpreted as the mitochondrial density within the neuronal population, setting the maximal ATP production rate, and the mitochondrial efficiency, governing the half-saturation constant, respectively. Then, we write the consumption rate of ATP as:

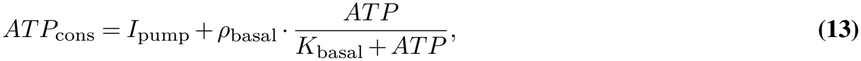

where *ρ*_basal_ is the maximal basal ATP consumption rate, and *K*_basal_ is the corresponding half-saturation constant.

### Parameter settings

The model parameters are defined as in Tables 1 and 2.

**Table 1.**
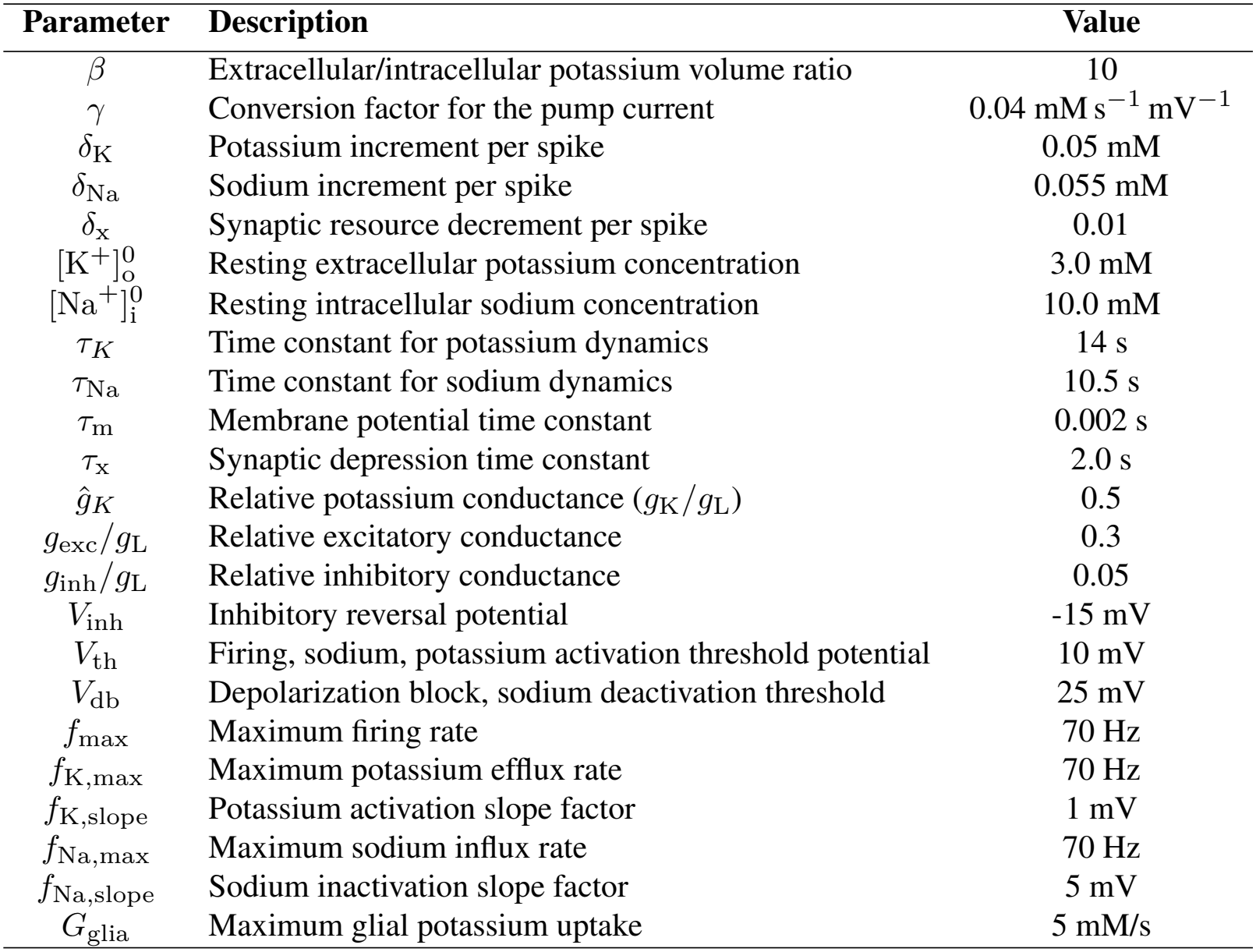
Fixed parameter set used for the extended Epileptor-2 model.

| **Parameter** | **Description** | **Value** |
|---|---|---|
| *β* | Extracellular/intracellular potassium volume ratio | 10 |
| *γ* | Conversion factor for the pump current | 0.04 mM s<sup>−1</sup> mV<sup>−1</sup> |
| *δ*<sub>K</sub> | Potassium increment per spike | 0.05 mM |
| *δ*<sub>Na</sub> | Sodium increment per spike | 0.055 mM |
| *δ*<sub>x</sub> | Synaptic resource decrement per spike | 0.01 |
| [K<sup>+</sup>]<sub>o</sub><sup>0</sup> | Resting extracellular potassium concentration | 3.0 mM |
| [Na<sup>+</sup>]<sub>i</sub><sup>0</sup> | Resting intracellular sodium concentration | 10.0 mM |
| *τ*<sub>*K*</sub> | Time constant for potassium dynamics | 14 s |
| *τ*<sub>Na</sub> | Time constant for sodium dynamics | 10.5 s |
| *τ*<sub>m</sub> | Membrane potential time constant | 0.002 s |
| *τ*<sub>x</sub> | Synaptic depression time constant | 2.0 s |
| *ĝ*<sub>*K*</sub> | Relative potassium conductance (*g*<sub>K</sub>/*g*<sub>L</sub>) | 0.5 |
| *g*<sub>exc</sub>/*g*<sub>L</sub> | Relative excitatory conductance | 0.3 |
| *g*<sub>inh</sub>/*g*<sub>L</sub> | Relative inhibitory conductance | 0.05 |
| *V*<sub>inh</sub> | Inhibitory reversal potential | -15 mV |
| *V*<sub>th</sub> | Firing, sodium, potassium activation threshold potential | 10 mV |
| *V*<sub>db</sub> | Depolarization block, sodium deactivation threshold | 25 mV |
| *f*<sub>max</sub> | Maximum firing rate | 70 Hz |
| *f*<sub>K,max</sub> | Maximum potassium efflux rate | 70 Hz |
| *f*<sub>K,slope</sub> | Potassium activation slope factor | 1 mV |
| *f*<sub>Na,max</sub> | Maximum sodium influx rate | 70 Hz |
| *f*<sub>Na,slope</sub> | Sodium inactivation slope factor | 5 mV |
| *G*<sub>glia</sub> | Maximum glial potassium uptake | 5 mM/s |

**Table 2.** Fixed parameter set used for the ATP dynamics.

| **Parameter** | **Description** | **Value** |
|---|---|---|
| *ATP*<sub>0</sub> | Initial condition for ATP | 5mM |
| *A*<sub>tot</sub> | Total concentration of ATP and ADP | 6 mM |
| *K*<sub>ATP</sub> | Half-saturation constant for *ρ*(ATP) | 0.01mM |
| *ρ*<sub>max</sub> | Maximum Na-K pump flux | 1 mM/s |
| *ATP*<sub>prod,max</sub> | Maximal ATP production rate | 0.29 mM/s |
| *K*<sub>prod</sub> | Inverse of the half-saturation constant governing ATP production | 0.526 mM<sup>−1</sup> |
| *K*<sub>basal</sub> | Half-saturation constant governing the basal ATP consumption rate | 0.15 mM |
| *ρ*<sub>basal</sub> | Basal ATP consumption maximal rate | 0.15 mM/s |

**Table 3.** Fixed parameter set for the electrophysiological model. The other HH parameters are set based on the original study [35].

| **Parameter** | **Description** | **Value** |
|---|---|---|
| *C*<sub>m</sub> | Membrane capacitance per unit area | 1.0 *μ*F cm<sup>−2</sup> |
| *g*<sub>Na</sub> | Sodium conductance | 120.0 mS cm<sup>−2</sup> |
| *g*<sub>K</sub> | Potassium conductance | 36.0 mS cm<sup>−2</sup> |
| *g*<sub>L</sub> | Leak conductance | 0.3 mS cm<sup>−2</sup> |
| *E*<sub>Na</sub> | Sodium reversal potential | 50.0 mV |
| *E*<sub>K</sub> | Potassium reversal potential | −77.0 mV |
| *E*<sub>L</sub> | Leak reversal potential | −54.4 mV |
| *g*<sub>c</sub> | Gain factor | −4.0 mS cm<sup>−2</sup> |

### Epilepsy regime classification protocol

A classification heatmap of four dynamical states — baseline, SLE, SELE, and SDLE — is used in this study. The discrimination between states was performed as follows.

If the mean membrane potential remains below 11 mV, the state is classified as baseline. If the model exhibits oscillations lasting less than 300 s, it is classified as a SLE; however if oscillatory activity persists beyond 300 s, it is classified as a SELE. This 5-minute threshold follows the operational definition of status epilepticus [42]. If the membrane potential is above 11 mV, non-oscillating, and the firing rate exceeds a tolerance threshold of 10^*−*5^ Hz, the state is also classified as a SELE [27].

If the firing rate falls below this threshold, the state is classified as a SDLE, corresponding to a sustained depolarization with suppressed neuronal activity, as described in the context of spreading depression driven by potassium accumulation and depolarization block [27, 43].

### Experimental data

The present study did not include new experimental recordings. Three previously published datasets [29, 44, 45] were used for model calibration.

The *in vitro* data set [44] consists of local field potential (LFP) recordings obtained from isolated CA1 hippocampal slices prepared from adult male Sprague-Dawley or Wistar rats (140–225 g, 5–7 weeks old). Transverse hippocampal slices (400 µm thick) were cut, and the CA3 region was surgically resected to isolate the CA1 network from the recurrent excitatory input normally provided by the Schaffer collaterals. Slices were maintained in an interface recording chamber (31–35 °C) and perfused with artificial cerebrospinal fluid (ACSF); epileptiform activity was induced by raising the extracellular potassium concentration from the physiological 3 mM to 8–10 mM, progressively increasing network excitability until spontaneous, recurrent seizure-like events (SLEs) emerged. LFPs were recorded using platinum/iridium wire microelectrodes (25 µm diameter, impedance *<*700 kΩ) positioned along the stratum pyramidale of CA1 with an interelectrode spacing of 55–65 µm, preamplified, amplified (500*×*), low-pass filtered at 3 kHz, and digitized at 5 kHz (Power1401 A/D converter, Spike2 software, CED). Under these conditions, seizures had a mean duration of 14.3± 0.8 s and were separated by interictal periods lasting on average 50.3± 2.4 s (*n* = 114 seizures from 17 slices), during which the network generated sustained high-frequency oscillatory activity (~190 Hz) reflecting the co-firing of a subset of pyramidal neurons.

The *in vivo* data set [45] consists of local field potential recordings from a chronic rat model of non-lesional temporal lobe epilepsy induced by intrahippocampal injection of tetanus toxin (TeNT). Under isoflurane anaesthesia, adult male Wistar rats (250–400 g) received a stereotaxically-guided injection of a minute dose of tetanus toxin (10 ng) into the right CA3 region of the dorsal hippocampus (AP *−*4.1 mm, L 3.9 mm, D 4.2 mm relative to bregma). Unlike status-epilepticus-based models (kainate, pilocarpine), this procedure does not trigger an initial status epilepticus nor widespread cell loss, thereby largely preserving the underlying network architecture. Recording electrodes were implanted bilaterally across several limbic structures; the present analysis focuses on the four channels obtained from twisted-pair bipolar electrodes placed in the right (ipsilateral) dorsal dentate gyrus (AP *−*4.6 mm, L 2.6 mm, D 3.3 mm) and right dorsal CA3 (AP *−*4.1 mm, L 4.2 mm, D 4.4 mm), i.e., the two structures closest to the injection site. Following a 5-day recovery period, animals were continuously video-EEG monitored; signals were amplified, band-pass filtered, and digitized at 5 or 10 kHz (16-bit resolution), depending on the acquisition system used (Intan RHD2132 or Neuralynx HS-27/Lynx-8). Seizures in this model display a hypersynchronous onset, characterized by an initial high-amplitude “heralding” discharge often accompanied by superimposed high-frequency oscillations, followed by sustained rhythmic ictal discharges; across the full cohort, seizures lasted on average 53.2 ± 3.9 s.

The neuronal ATP dataset [29] was obtained from previously published fiber-photometry recordings in Thy1-ATeam transgenic mice expressing the cytosolic FRET-based ATP sensor ATeam1.03YEMK in neurons. Epileptic activity had been induced by rapid hippocampal kindling in the original study. In the present work, the previously acquired ATP-sensitive fluorescence time series were used to constrain the temporal characteristics of ATP depletion and recovery in the model. As described in the original publication [29], ATP-related signals were estimated from the difference between normalized fYFP and directly excited dYFP fluorescence, which reduces confounding effects of changes in blood volume and cytosolic pH. Full experimental and signal-processing procedures are described in the original publication.

## Code and Data Accessibility

All code supporting the findings of the modeling study are publicly available at https://github.com/GuillaumeGirier/The-Role-of-ATP-and-Ion-Activity-in-the-Emergence-of-Epileptiform-Activity The previously acquired *in vivo* and *in vitro*-related experimental data used in this study are available from Premysl Jiruska upon reasonable request. The previously acquired ATP-related experimental data used in this study are available from Ko Matsui upon reasonable request.

## Results

The original Epileptor-2 model was originally designed to reproduce *in vitro* seizure-like events [30], as recorded in pyramidal neurons of the rat entorhinal cortex following bath application of elevated extracellular potassium (8.5 mM). Fig. 2 shows a schematic representation of the extended Epileptor-2 dynamics under both homeostatic conditions (extracellular potassium concentration at 3 mM, keeping the model in a resting state) and epileptiform conditions. In the latter case, an increase in extracellular potassium depolarizes the neural population, which in turn directly affects ion flux across the membrane through firing-rate-dependent ion transfers. This leads to an accumulation of intracellular sodium and extracellular potassium, which the Na^+^/K^+^-ATPase (NKA) then compensates for. This compensatory mechanism drives periodic SLEs in the model and progressively depletes the available ATP pool.

**Fig. 2.**
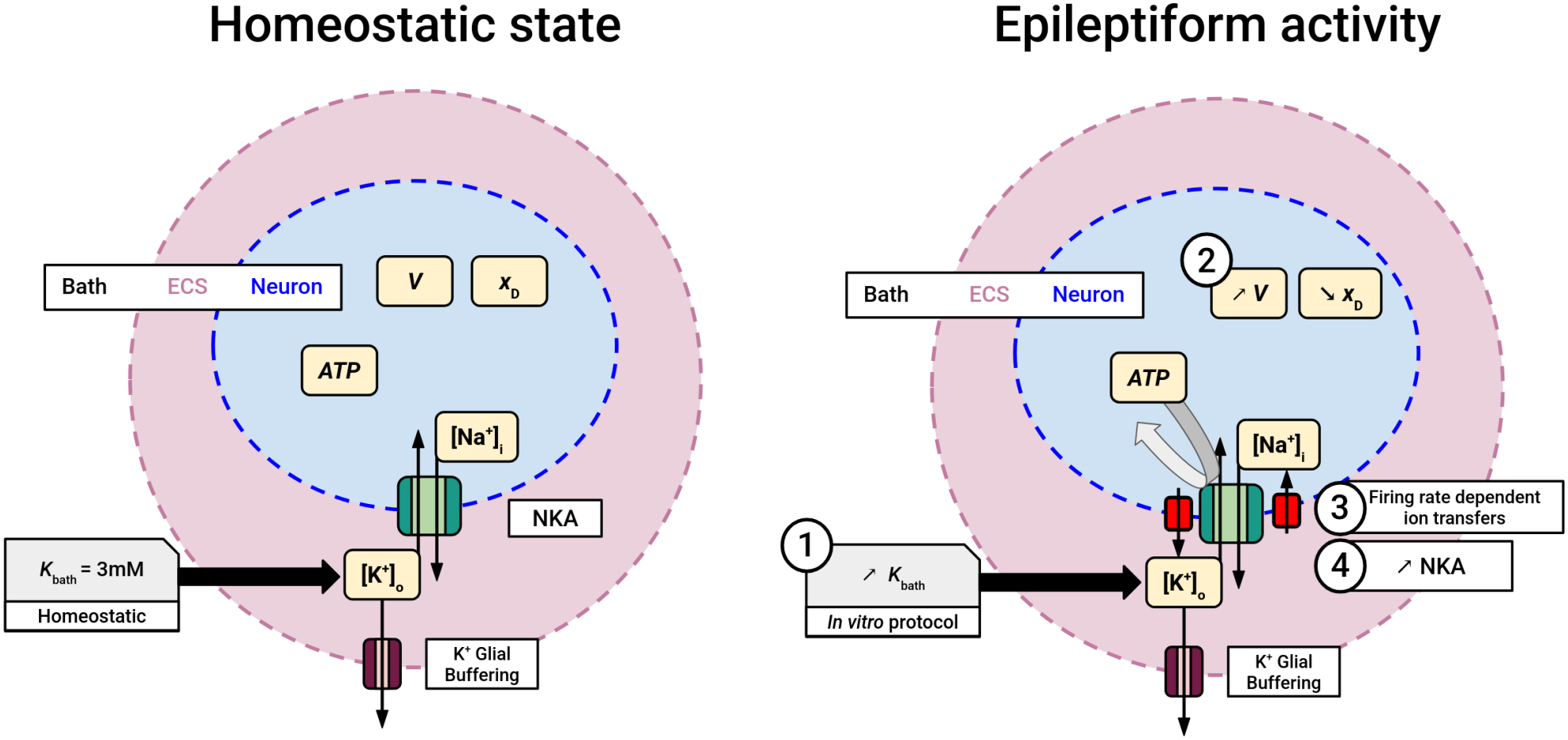
Schematic representation of extended Epileptor-2 dynamics under homeostatic and epileptiform conditions. Under homeostatic conditions, extracellular potassium concentration is maintained at *K*_bath_ = 3 mM, keeping the model in a resting state, with balanced ion exchange between the neuron, the extracellular space (ECS), and the bath via the Na^+^/K^+^-ATPase (NKA) and K^+^ glial buffering. Under epileptiform conditions, (1) an increase in bath potassium concentration (*K*_bath_), mimicking the *in vitro* protocol, raises extracellular potassium; (2) this depolarizes the membrane potential (*V*) and reduces the slow permittivity variable (*x*_D_); (3) the resulting firing-rate-dependent ion transfers drive an accumulation of intracellular sodium ([Na^+^]_i_) and extracellular potassium ([K^+^]_o_); (4) this triggers increased NKA activity, which compensates for the ion imbalance at the cost of depleting the available ATP pool. Together, these mechanisms generate periodic seizure-like events (SLEs) in the model.

For comparison with experimental data, Fig. 3.A shows local field potential recordings from CA1 hippocampal slices prepared from male Sprague-Dawley or Wistar rats, in which epileptiform activity was induced by gradually elevating the extracellular potassium concentration until spontaneous seizure-like events emerged [44]. Elevated extracellular potassium can be incorporated in the model as a diffusion process from a potassium bath, which then generates periodic SLEs with a regular temporal organization [30, 31]. As shown in Fig. 3.B, the deterministic version of the extended Epileptor-2 model reproduces the behavior observed experimentally (Fig. 3.A), generating spontaneous and recurrent SLEs. This is the version of the model adopted throughout the present study.

**Fig. 3.**
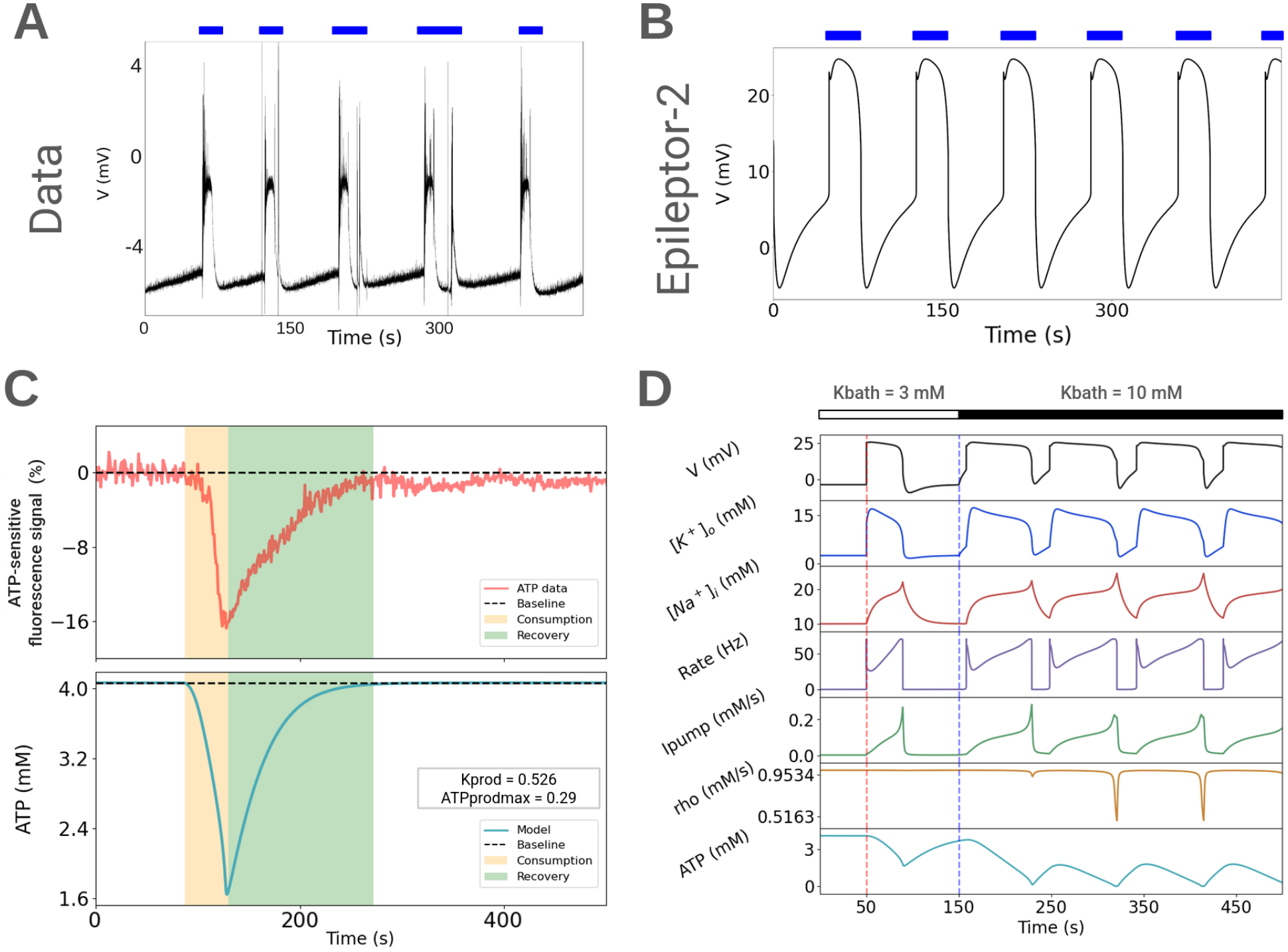
Deterministic seizure-like dynamics of the extended Epileptor-2 model and model calibration against experimental ATP consumption and recovery: (A) experimental time series exhibiting seizures induced by increasing the potassium concentration of a bath; (B) extended Epileptor-2 time series. Blue boxes indicate when the data or model exhibit a seizure. The following panels illustrate ATP consumption and recovery dynamics in the model: (C) calibration of the extended Epileptor-2 model (bottom panel) against experimental data (ATP-sensitive fluorescence signal; top panel). An SLE is induced in the model by applying a transient increase of extracellular potassium concentration(t_stim_ = 150 s) (D) time series of the model calibrated against ATP data from panel (C), showing SLEs under two conditions: transient extracellular potassium increase of 10 mM (red vertical dashed line), and a sustained elevation of *K*_bath_ to 10 mM starting at *t* = 150 s (blue vertical dashed line). For more details about the data set, refer to Section Experimental data. The modified parameters for this figure are: *ATP*_prod,max_ = 0.29mM/s, *K*_prod_ = 0.526mM^*−*1^, G_glia_ = 5 mM*/*s.

ATP availability plays a central role in sustaining ion homeostasis during neuronal activity, and its depletion is a key factor in the transition toward pathological dynamics [46]. To capture this dependency, ATP-dependent NKA dynamic is incorporated into the model. To obtain physiological duration of ATP consumption and recovery, the parameters *ATP*_prod,max_ and *K*_prod_, which respectively modulate the maximal ATP production rate and the ATP half-saturation constant, appear to be suitable candidates to calibrate the model against the experimental ATP-sensitive fluorescence signal.

The baseline ATP level is kept within a physiologically plausible range: intracellular ATP in brain tissue has been reported at 2.88 ± 1.33 mM [47], with regional variation from approximately 2 mM in the cortex to 4 mM in the putamen and hippocampus [48], and broader estimates place intracellular ATP between 3–10 mM [49]. Moreover, under normal conditions, extracellular ATP concentrations are normally very low, but can rise sharply when ATP is released from cells under pathological conditions such as brain trauma, hypoxia/ischemia, or excessive neuronal activity [50].

In Fig. 3.C, the model parameters are calibrated against the experimental ATP fluorescence signal. It should be noted that this signal is not calibrated to absolute ATP concentration, and the relationship between fluorescence intensity and ATP concentration is not necessarily linear. The experimental trace therefore constrains the timing and qualitative profile of ATP depletion and recovery, but not the absolute concentration nor the quantitative amplitude of ATP changes. Under these constraints, *ATP*_prod,max_ = 0.29 mM/s and *K*_prod_ = 0.526 mM^*−*1^ are identified to reproduce the overall timescale of ATP depletion and recovery.

Fig. 3.D illustrates the dynamical consequences of this calibration. A transient extracellular potassium elevation is applied at *t* = 50 s, under conditions where *K*_bath_ remains below the threshold for spontaneous SLE generation. This perturbation transiently drives the system into a seizure-like state, during which NKA activity increases to restore ionic homeostasis. The resulting ATP depletion directly reflects the surge in NKA activity, consistent with the explicit coupling between pump flux and ATP consumption in Eq. (13). At *t* = 150 s, *K*_bath_ is raised to 10 mM, crossing the threshold for sustained rhythmic SLE generation. Under this condition, periodic seizure activity drives recurrent episodes of ATP depletion, and the system reaches a dynamic equilibrium in which mitochondrial ATP production balances NKA-driven consumption on each cycle.

Now that we have established the system dynamics as function of ATP-related parameters, we investigate the dynamical transitions driven by changes in astrocytic potassium buffering.

Fig. 4.A shows time series of the model for different *G*_glia_ and *K*_bath_ parameter sets. Four states are possible: baseline, SLE, SELE, or SDLE. For more details about the classification protocol, refer to Section Epilepsy regime classification protocol. In Regime 1, astrocytic buffering, at this value of *G*_glia_, keeps the extracellular potassium concentration sufficiently low to maintain the membrane potential at its resting value. When *G*_glia_ is increased to 5 mM/s (with *K*_bath_ = 10 mM, Regime 2), the model transitions to seizure-like events (SLEs) lasting approximately 50 s each. Reducing *G*_glia_ to 4.1 mM/s (Regime 3) prolongs these events beyond 300 s, driving the system into a status-epilepticus-like event (SELE). A further reduction of *G*_glia_ to 3.5 mM/s (Regime 4) results in a sustained SELE, from which the system does not return to baseline.

**Fig. 4.**
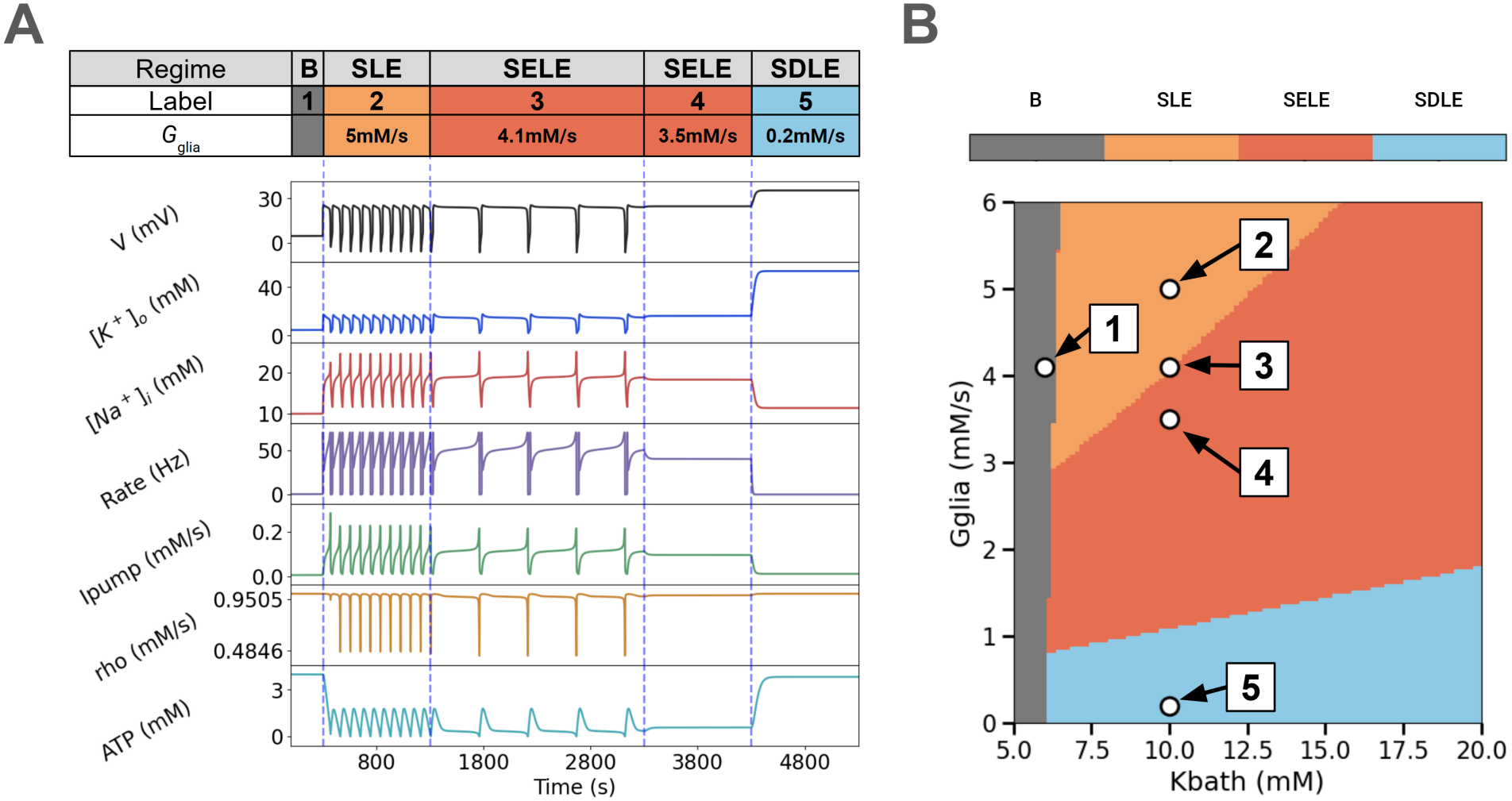
Astrocytic potassium buffering controls distinct dynamical regimes in the model. (A) Time series of the model with *K*_bath_ fixed at 10mM, except for (1) where *K*_bath_ = 6mM. Four states are possible: baseline (B), seizure-like event (SLE), Status Epilepticus-like event (SELE), or Spreading Depression-like event (SDLE). The maximum glial potassium uptake varies during the different regimes: (1) G_glia_ = 4.1mM/s, (2) 5mM/s, (3) 4.1mM/s, (4) 3.5mM/s and (5) 0.2mM/s. (B) Heatmap of the model dynamics with respect to *G*_glia_ and *K*_bath_.

Finally, Regime 5 is a limiting case where, for *G*_glia_ = 0.2mM/s, the membrane potential stabilizes at a high value (around 30 mV), potassium reaches pathologically high levels (up to 40 mM), and the firing rate is close to zero. This scenario corresponds to the experimentally observed conditions of spreading depression. Given the potential limitations of the model, we refer to this dynamic regime as spreading depression like event (SDLE). In this regime, further increases in extracellular K^+^ have little effect on pump activity, and the pump becomes governed mainly by the intracellular Na^+^ concentration. Consequently, despite strong K^+^ imbalance, when intracellular Na+ returns close to reference value, the pump activity decreases allowing ATP to return to its baseline level. It should be noted that sodium influx in our model depends on firing activity, hence Na^+^ entry ceases during depolarization block. In real neurons, persistent and non-inactivating sodium currents, may sustain Na^+^ influx in this state, contributing to elevated pump activity and ATP consumption.

In Fig. 4.B, a heatmap of the model’s dynamics are represented as a function of *G*_glia_ and *K*_bath_. The numbered labels correspond to the same regimes as in Fig. 4A. When *K*_bath_ is too low (below 6 mM), regardless of the value of *G*_glia_, the model will remain in the baseline state. When the value of *K*_bath_ is increased and the value of *G*_glia_ is high, then the system exhibits SLEs. Gradually reducing *G*_glia_ then leads to a transition to SELEs and SDLEs at very low values of *G*_glia_. For instance, if *K*_bath_ = 10 mM, then SLEs are observed for *G*_glia_ *>* 4 mM/s, SELEs are observed for *G*_glia_ between 1 mM/s and 4 mM/s, and SDLEs are observed at *G*_glia_ *<* 1 mM/s.

We now investigate the relationship between *G*_glia_ and *ATP*_prod,max_, and between *G*_glia_ and *K*_prod_, in order to better understand the complementarity of these parameters in governing the transitions between the different dynamical states of the model.

In Fig. 5.A, the heatmap depicts the dynamical states of the model as a function of *G*_glia_ and *ATP*_prod,max_. For high values of both parameters, the model remains in the baseline state: a high *G*_glia_ enables efficient glial uptake of extracellular potassium, while a high *ATP*_prod,max_ ensures that sufficient ATP is available to sustain ion homeostasis, together preventing the onset of pathological activity. As *G*_glia_ is progressively reduced, the model transitions out of the baseline state, with the resulting dynamics depending on the corresponding value of *ATP*_prod,max_: for higher *ATP*_prod,max_, the model first enters a regime of seizure-like events (SLEs), whereas for lower *ATP*_prod,max_, it instead transitions directly into Status Epilepticus-like events (SELEs), reflecting a reduced capacity to restore ion and metabolic balance between discharges. Finally, when *G*_glia_ is reduced below approximately 1 mM*/*s, glial potassium clearance becomes insufficient regardless of *ATP*_prod,max_, and the model enters a depolarization block.

**Fig. 5.**
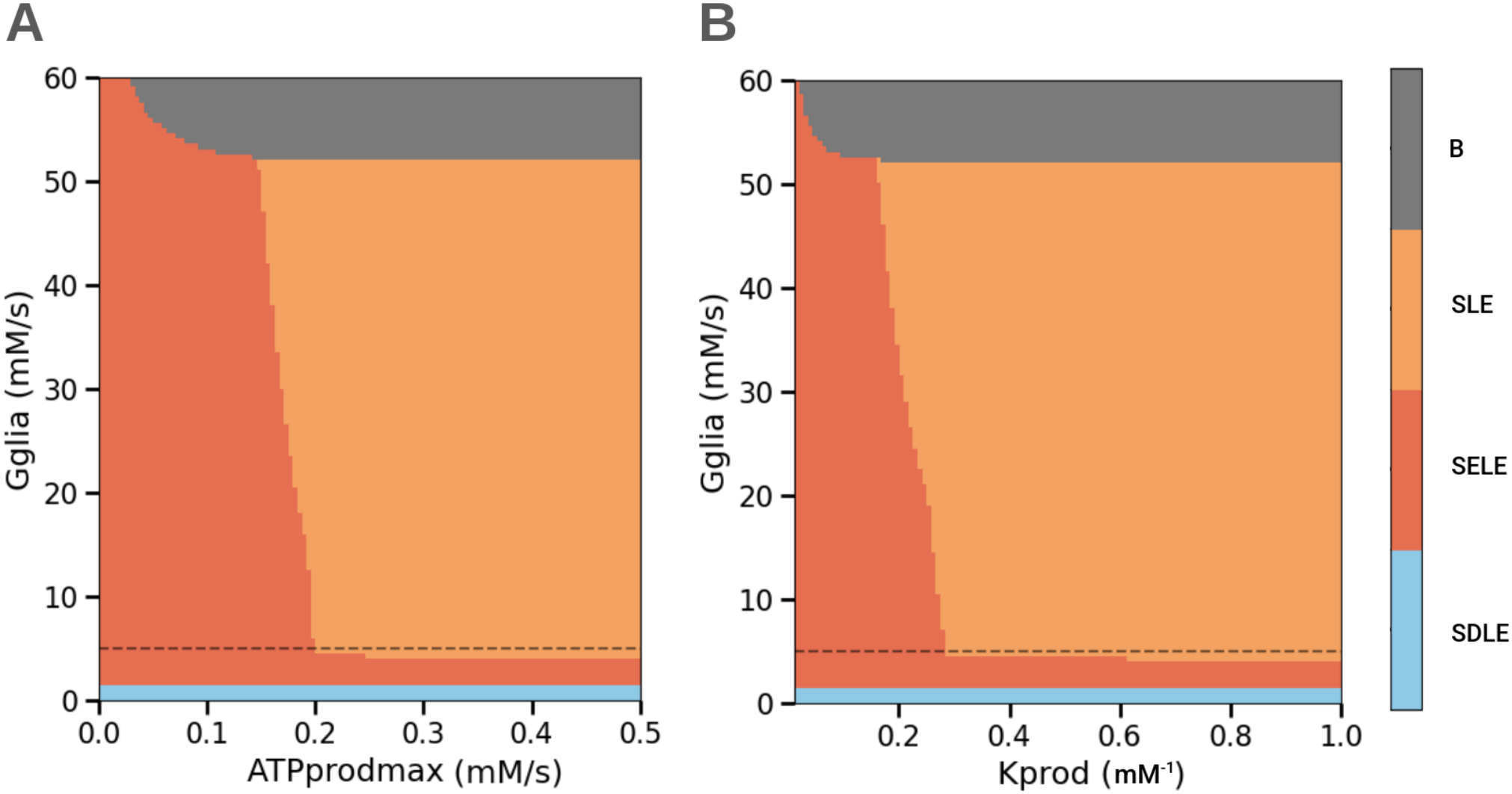
Heatmaps of model dynamics as a function of *G*_glia_ and either (A) *ATP*_prod,max_ or (B) *K*_prod_. The heatmaps describe the possible dynamics of the model: baseline (B), seizure-like event (SLE), Status Epilepticus-like event (SELE), or Spreading Depression-like event (SDLE). Horizontal black dashed lines indicate the parameters chosen for Fig. 3. For this figure, *K*_bath_ is set to 10 mM; for (A), *K*_prod_ = 0.526mM^*−*1^, and for (B), *ATP*_prod,max_ = 0.29mM/s.

A comparable analysis is presented in Fig. 5.B, this time examining the joint influence of *G*_glia_ and *K*_prod_ on the model’s dynamics. This heatmap is qualitatively identical to the one obtained for *ATP*_prod,max_ (Fig. 5.A), which directly follows from the structure of the ATP production term. Since ATP production increases monotonically with both *ATP*_prod,max_ and *K*_prod_, the two parameters act on ATP production in an equivalent manner. Thus, increasing either one, similarly enhances the model’s ability to sustain ion homeostasis. This explains why the *{G*_glia_, *K*_prod_*}* heatmap reproduces the same qualitative organization of baseline, SLE, SELE, and depolarization block regions as the *{G*_glia_, *ATP*_prod,max_*}* heatmap.

However, the biological interpretation of these two parameters differs, owing to their distinct roles within the ATP production equation: *ATP*_prod,max_ reflects the maximal production capacity, akin to mitochondrial density, whereas *K*_prod_ reflects the sensitivity of production to substrate availability, akin to mitochondrial efficiency. Fig. 5 thus shows that impaired mitochondrial ATP production can drive the transition from SLEs to SELEs. In Supplementary Material ATP production parameter variation, we further show that this transition proceeds through a progressive lengthening of seizure duration, until it exceeds 300 s, the defining threshold of a SELE [42], ultimately leading to a persistent SELE state, for *G*_glia_ set to 5mM/s.

Additionally, in Supplementary Material The role of oxygen in emergence of epileptiform activity, we show a dynamic map similar to Fig. 5.A but with oxygen as the metabolic resource. The goal of this comparison is to motivate the use of ATP as the primary metabolic variable, since it is the direct substrate of the NKA pump whose flux *ρ* we monitor, but also to develop a critical point of view on the classification method we use.

The results presented in this paper also rely on the definition of the model’s firing rate function, which depends on two parameters: *V*_th_, the firing threshold, and *V*_db_, the depolarization block threshold (Eq. (7)). These parameters therefore play an essential role in the transitions between the model’s dynamical states.

In Fig. 6.A, we present heatmaps of the model’s dynamics as a function of these two parameters versus *K*_bath_. Regarding the pair {*V*_th_, *K*_bath_}, note that the firing threshold is also linked to the potassium and sodium activation function parameters (see Eq. (8) and Eq. (9)). For high values of *K*_bath_, the model exhibits SDLEs at high *V*_th_, or SELEs as *V*_th_ is reduced. As *K*_bath_ decreases, the model switches from SDLEs to baseline for high *V*_th_ values. When *V*_th_ is lower, the model dynamic can switch from SELEs to either SLEs or baseline. Upon further reduction of *K*_bath_, SLEs and baseline-state are observed. Interestingly, this reveals that certain values of *V*_th_ allow the model to generate SLEs even at *K*_bath_ = 3 mM, the homeostatic extracellular potassium concentration, without requiring the elevated bath potassium typically used to reproduce *in vitro* experimental conditions.

**Fig. 6.**
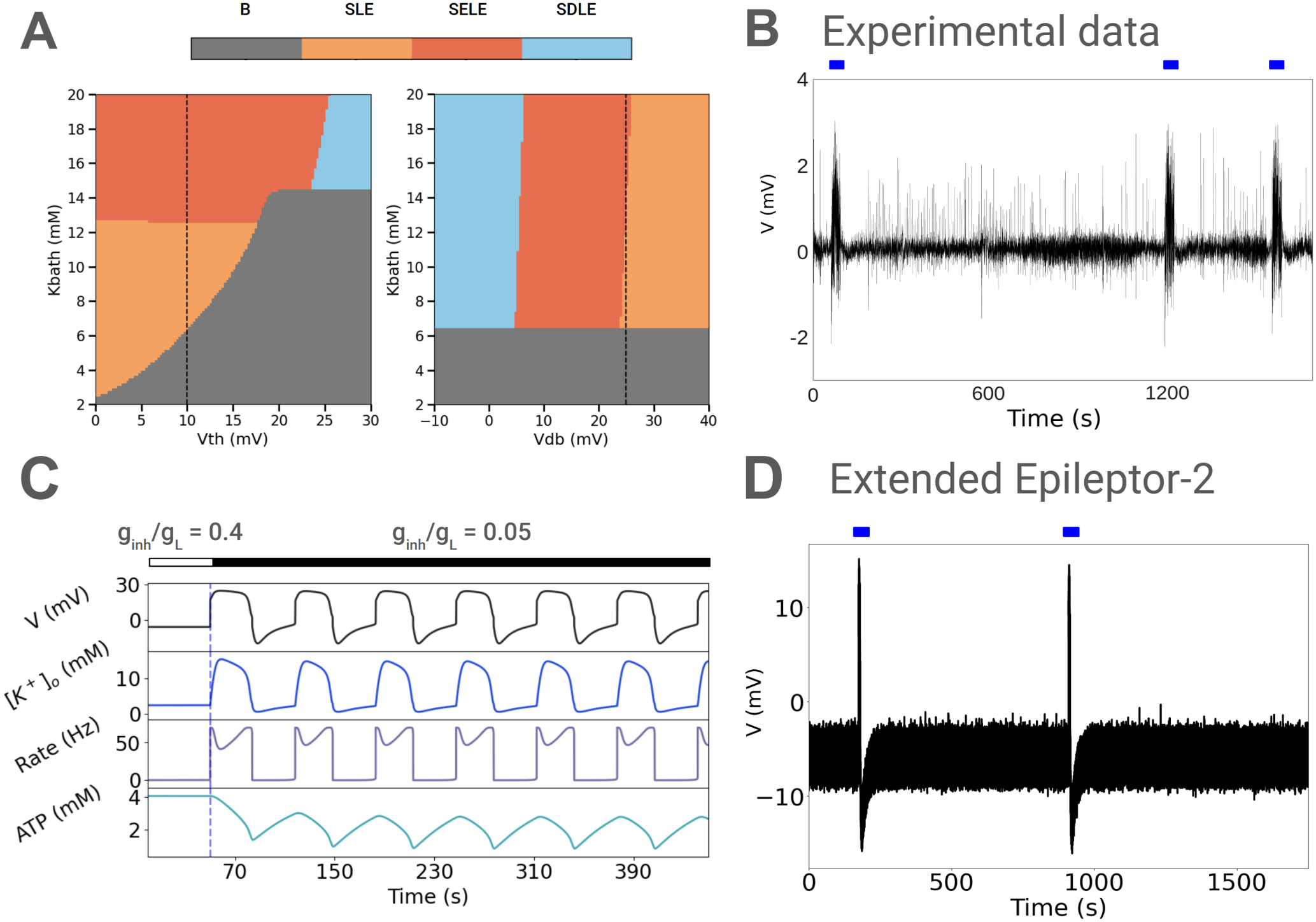
Reduced inhibition at a lowered firing threshold drives SLEs, and voltage noise reproduces stochastic *in vivo* dynamics. (A) Heatmaps of model dynamics as a function of *K*_bath_ and either the firing threshold potential, *V*_th_ (*V*_db_ = 25 mV), or the depolarization block threshold, *V*_db_ (*V*_th_ = 10 mV), describing the possible dynamics of the model: baseline (B), seizure-like event (SLE), Status Epilepticus-like event (SELE), or Spreading Depression-like event (SDLE). Values used in the previous figures are indicated by vertical black dashed lines. *G*_glia_ is set to 5 mM*/*s. (B) Experimental data obtained from a rat tetanus toxin model of temporal lobe epilepsy, recorded using twisted-pair electrodes implanted in the right dentate gyrus and right CA3. For more details about the data set, refer to Section Experimental data. (C) Time series of the model for *V*_th_ = 0 mV, showing SLEs through a reduction of the inhibitory synaptic conductance *g*_inh_*/g*_L_. As indicated by the heatmap in (A), lowering *V*_th_ from 10 mV to 0 mV enables SLE generation at a physiological bath potassium concentration (*K*_bath_ = 3 mM). Initially, SLEs are prevented due to a high value of *g*_inh_*/g*_L_. Its subsequent reduction weakens the inhibitory synaptic drive and leads to SLE generation. The blue dashed vertical line indicates the *g*_inh_*/g*_L_ switch. (D) The output of the stochastic model showing randomly occuring SLEs similar to *in vivo* recordings. Blue boxes mark SLE in the data or in the model. Parameter values are: *V*_th_ = 0 mV and *g*_inh_*/g*_L_ = 0.05.

In the case of the {*V*_db_, *K*_bath_} heatmap, note that the depolarization block threshold is also linked to the sodium deactivation function. In the second heatmap, for almost all values of *K*_bath_, the model exhibits SDLEs, SELEs, and SLEs as *V*_db_ increases. As *K*_bath_ is reduced, any value of *V*_db_ drives the dynamics to baseline-state. Unlike the {*V*_th_, *K*_bath_} heatmap, however, no value of *V*_db_ allows the model to generate SLEs at the homeostatic potassium concentration (*K*_bath_ = 3 mM), indicating that this effect is specific to the modulation of the firing threshold rather than the depolarization block threshold. To show the effect of the firing rate on the model dynamic, we produced several additional {*G*_glia_, *ATP*_prod,max_}-heatmaps where we varied *V*_th_ and *V*_db_ (see Supplementary Material Firing rate variation effect on model dynamic).

One of the questions we also aim to address is whether the extended Epileptor-2 model can reproduce *in vivo*-like results. In Fig. 6.B, the experimental time series [45] (see Section Experimental data for more details) consist of four-channel recordings from a rat tetanus toxin model of temporal lobe epilepsy, obtained using twisted-pair electrodes implanted in the right dentate gyrus and right CA3; the toxin was injected into the right CA3. Tetanus toxin acts by cleaving VAMP-1 and VAMP-2, two proteins essential for vesicular synaptic transmission, within the injected hippocampal region [45]. This cleavage abolishes both spontaneous and evoked inhibitory postsynaptic currents locally, while also markedly reducing excitatory postsynaptic currents.

Based on the information extracted from the {*V*_th_, *K*_bath_} heatmap (Fig. 6.A), it appears possible to generate SLEs by reducing the initial value of *V*_th_ (from 10 mV to 0 mV) while keeping *K*_bath_ sufficiently low (3 mM) in the extended Epileptor-2 model. To validate this prediction, we simulated the deterministic extended Epileptor-2 for *V*_th_ = 0mV, and tracked the resulting dynamics through the temporal evolution of the membrane potential *V*, the extracellular potassium concentration [K^+^]_o_, the firing rate, and the ATP concentration (Fig. 6.C). Note that the relative inhibitory conductance *g*_inh_*/g*_L_ = 0.05 is the default parameter value of the extended Epileptor-2 model. At *g*_inh_*/g*_L_ = 0.05, the model exhibits recurrent SLEs, whereas increasing *g*_inh_*/g*_L_ to 0.4 suppresses seizure activity and restores the model to a resting state.

Finally, to demonstrate that the extended Epileptor-2 model can reproduce activity similar to *in vivo* recordings shown in Fig. 6.B, we consider a stochastic version of the model. As shown in Fig. 6.D, noise present in the voltage equation leads to irregularly timed SLEs and aperiodic interictal intervals. Thus, the model reproduces the temporal irregularity characteristic of *in vivo* epileptic recordings.

## Discussion

In this study, we developed an extension of the Epileptor-2 framework by incorporating ATP-dependent energetic constraints on Na-K pump dynamics, together with astrocytic potassium buffering. We examined how these mechanisms, together with neuronal excitability thresholds, jointly shape seizure dynamics and their transitions between distinct regimes.

We first showed that the model reproduces the recurrent SLEs observed in *in vitro* electrophysiological recordings from hippocampal slices, and that its ATP dynamics can be calibrated against in vivo ATP-sensitive fluorescence measurements, capturing the timescales of ATP depletion and recovery. We then showed that astrocytic potassium buffering governs a broader spectrum of transitions, from baseline activity to SLEs, SELEs, and ultimately SDLEs, depending on the efficiency of glial potassium uptake. Examining the joint influence of astrocytic buffering and ATP-related parameters further revealed that these two mechanisms act in a complementary but quantitatively distinct manner. Finally, we showed that neuronal excitability and depolarization block thresholds constitute an additional, independent lever governing these transitions, and that tuning these thresholds together with inhibitory efficacy, combined with stochastic fluctuations, allows the model to reproduce the irregular seizure dynamics characteristic of *in vivo* recordings.

Previously, only a few modelling approaches have incorporated metabolic constraints into seizure dynamics and most of these have explicitly considered oxygen homeostasis rather than ATP dynamics. In particular, Wei et al. [26, 27] developed a biophysical model in which oxygen concentration is coupled to NKA activity, thereby capturing how hypoxia can directly modulate neuronal excitability and seizure generation. This oxygen-based formulation provides a direct link between vascular supply, diffusion, and neuronal energy demand, and successfully reproduces several experimental observations, including hypoxia-induced seizures and layer-dependent oxygen gradients. In contrast, our approach focuses on intracellular ATP dynamics as the direct energetic variable controlling pump efficacy. To compare the two approaches, we also implemented a version of the extended Epileptor-2 with oxygen as the metabolic resource (see Supplementary Material The role of oxygen in emergence of epileptiform activity).

To our knowledge, the only other computational study about ATP in epilepsy [28] coupled electrophysiology to a detailed multi-compartment metabolic model tracking oxygen dynamics. Our approach instead adopts a reduced, self-contained ATP equation governed by Michaelis-Menten production and consumption terms, directly coupling pump activity to ATP availability without explicitly resolving oxygen or lactate dynamics. Our model therefore implicitly assumes that oxygen and glucose supply is not a limiting factor in ATP production. It is worth noting that [28] also couples glial potassium buffering to ATP availability, albeit to astrocytic ATP specifically. Our results reveal that, within the present model, ATP depletion and impaired astrocytic potassium clearance produce distinct effects on pathological dynamics. It should be noted, however, that this separation partly reflects the model structure itself, in which neuronal NKA activity and glial potassium uptake are implemented as largely independent mechanisms, with astrocytic potassium buffering not coupled to astrocytic ATP availability. Whether this dissociation holds physiologically therefore remains an open question. This distinction is further motivated by the fact that neuronal and astrocytic ATP dynamics are known to differ substantially, with neurons relying preferentially on oxidative phosphorylation while astrocytes are comparatively more dependent on glycolysis for ATP production [28]. This choice provides a computationally efficient framework suitable for long-timescale simulations of seizure dynamics, while preserving the essential energetic feedback between neuronal activity and pump efficacy.

Experimental recordings of ATP dynamics in epileptic tissue remain rare, making the dataset used in this work [29] particularly valuable as one of the few available time-resolved measurements linking seizure activity to putative metabolic changes. However, these measurements are not direct readouts of ATP concentration: they are derived from fluorescence-based reporters and should therefore be interpreted as relative, unitless ATP-sensitive fluorescence signals rather than calibrated biochemical quantities. Throughout this work, we carefully distinguish between the experimentally measured ATP-sensitive fluorescence signal and the modeled ATP concentration variable, which necessarily carries physical units.

As emphasized by the original study, the ATP-sensitive fluorescence signal does not provide access to absolute ATP concentrations, nor can variations be interpreted in proportional or percentage terms. In addition, the relationship between the fluorescence signal and the underlying ATP concentration is not known to be linear. Consequently, while the data robustly capture qualitative trends—such as decreases in signal during seizures and recovery afterward—they do not allow a direct quantification of ATP consumption or metabolic cost. In this context, we focus our analysis on reproducing robust temporal features of the signal, in particular the duration of ATP depletion and recovery phases, rather than their amplitude.

Our present simplified ATP formulation does not fully recapitulate the experimental ATP-sensitive fluorescence signal. In particular, the model captures the overall timescale of ATP depletion and recovery but not finer waveform features. Moreover, the modeled ATP concentration relaxes to a fixed baseline after each seizure, whereas experimental signals suggest that ATP levels may in some cases overshoot baseline after seizure termination, potentially reflecting compensatory metabolic upregulation.

In addition, our model predicts that the duration of ATP concentration depletion scales with seizure severity and duration, since ATP consumption is tightly coupled to NKA activity during epileptic discharges. In contrast, experimental ATP-sensitive fluorescence recordings suggest that the duration of signal decrease can remain approximately constant across seizures of different lengths, including prolonged after-discharges. This discrepancy highlights a limitation of current modeling assumptions and suggests that additional regulatory or buffering mechanisms may be involved in shaping ATP recovery dynamics in biological tissue.

Extracellular potassium regulation is well established as a central determinant of seizure generation and termination, with activity-dependent ion changes driving transitions between interictal, ictal, and depolarized states [14–20], and impaired astrocytic buffering incorporated as a seizure-promoting mechanism in several models [15, 18, 19, 26, 27, 51].

Here, we emphasize glial potassium uptake as a critical control parameter for these transitions. By varying *G*_glia_, we show that strong buffering can suppress SLEs even under elevated potassium in the bath, indicating that seizure generation depends on the balance between accumulation and glial reuptake rather than potassium increase alone. However, within the present model, impaired glial potassium clearance does not by itself drive the transition from baseline to seizure activity at near-physiological potassium levels. Rather, reduced buffering capacity primarily determines the progression and severity of pathological states once extracellular potassium load is sufficiently elevated, promoting transitions from SLEs toward SELEs and SDLEs. This interpretation is supported by experimental evidence showing that neuronal hyperactivity can itself impair astrocytic potassium clearance through alkalization and gap-junction uncoupling [21], suggesting that buffering failure may constitute a positive-feedback loop rather than solely an externally imposed reduction in glial capacity.

Our results demonstrate a clear dissociation between ATP depletion and astrocytic potassium clearance in shaping pathological regimes. Severe ATP reductions promote SELEs rather than SDLEs, even when ATP production is abolished and NKA activity vanishes (see Supplementary Material ATP production parameter variation). In this limit, glial uptake and diffusion to the bath, both ATP-independent in the model, keep extracellular potassium bounded, so that the membrane potential settles near *V*_db_, where firing persists. The positions of *V*_th_ and *V*_db_ in *f* (*V*) therefore determine whether the system sustains firing or becomes silent under energy depletion.

In contrast, SDLEs emerge when potassium clearance is impaired through glial buffering failure. In this case, the system is no longer able to regulate extracellular potassium accumulation, leading to uncontrolled depolarization, loss of neuronal firing, and a transition to a depolarized quiescent state. Importantly, our simulations suggest that while metabolic stress (via ATP depletion) can promote seizure prolongation and SELE regimes, it is the failure of potassium reuptake that enables both SELE-to-SDLE transitions and direct entry into SDLE states.

It should be noted that the terms “status epilepticus-like” and “spreading depression-like” are used here as operational labels to classify distinct dynamical regimes of the model, rather than as direct equivalents of the corresponding clinical conditions. The 300-s threshold defining SELEs is grounded in the clinical definition of status epilepticus [42], but remains an operational criterion adapted to the present modeling framework. Similarly, the depolarized state classified as SDLE does not explicitly reproduce spatial propagation, which is a defining feature of biological spreading depolarization. These states should therefore be understood as model-defined analogues that capture key qualitative features of the corresponding pathological conditions, while remaining agnostic about their full biological complexity.

In this work, we extended the Epileptor-2 framework by incorporating ATP-dependent NKA modulation together with astrocytic potassium buffering. While ion mechanisms of seizure generation are well established, ATP dynamics remain largely underexplored despite their direct role in sustaining ion homeostasis. Our results show that ATP depletion primarily controls seizure duration and promotes prolonged SELEs, whereas SDLEs arise from impaired potassium clearance or variation in the neuronal excitatory characteristics, revealing a clear separation between metabolic limitation and astrocytic failure. Overall, this work highlights ATP and ion dynamics as key determinants of seizure generation and underscores the need for models that integrate energy metabolism and ion regulation to better understand epileptic and related pathophysiological states.

## ACKNOWLEDGEMENTS

GG, HS, JK, PJ and JH were supported by the ERDF-Project Brain dynamics (No. CZ.02.01.01/00/22_008/0004643), awarded to JH. GG, and HS were supported by a Lumina-Quaeruntur fellowship (LQ100302301) by the Czech Academy of Sciences, awarded to HS. GG, HS, and JH were supported by the long-term strategic development financing of the Institute of Computer Science (RVO:67985807) of the Czech Academy of Sciences (awarded to JH). KM was supported by JSPS KAKENHI Grant Number 25K02373. PJ and AS were supported by the Ministry of Health of the Czech Republic grant (NW24-08-00394). PJ was supported by the Ministry of Health of the Czech Republic grant (NW26-04-00517). PJ and JK were supported by the Ministry of Education, Youth and Sports of the Czech Republic (EU Next Generation EU: LX22NPO5107), and Charles University through the EXCITE (UNCE24/MED/021). JK and AS were supported by Charles University through the PRIMUS (23/MED/011) project. Access to CESNET storage facilities was provided by the e-INFRA CZ project under the programme “Projects of Large Research, Development, and Innovation Infrastructures” (LM2018140).

## Supporting information

### Electrogenic contribution of *I*_pump_ to membrane voltage

Fig. 7 shows how interseizure and seizure durations vary with the maximal pump rate *ρ*, depending on whether the NKA current, *I*_pump_*/γ*, is included in the membrane voltage equation. The term 1*/γ* indicates whether this contribution is present (1*/γ* = 25, green squares) or absent (1*/γ* = 0, blue triangles) from the voltage dynamics. The value 1*/γ* = 25 is extracted from the literature [26].

**Fig. 7.**
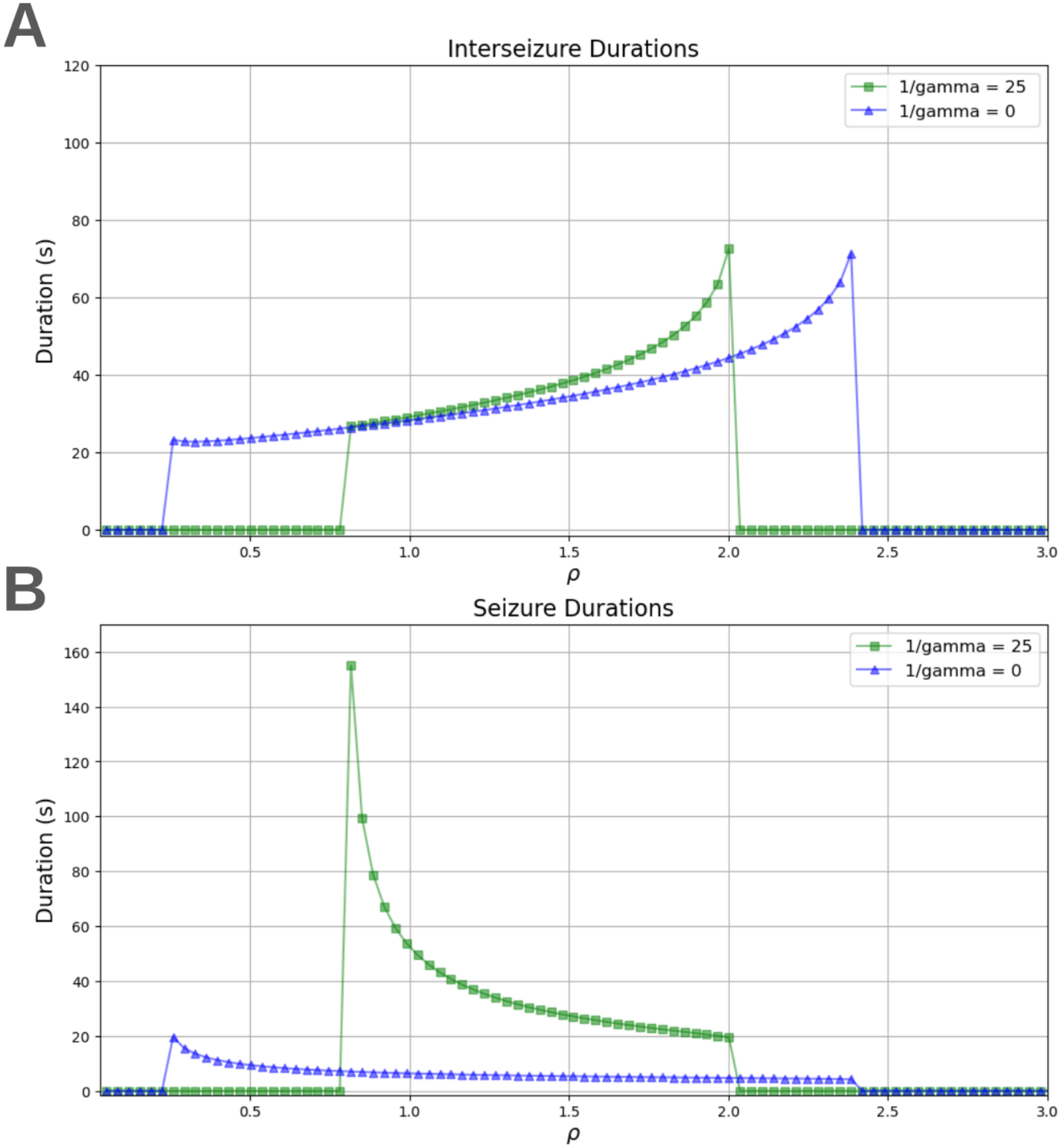
Inter-SLE interval (A) and SLE duration (B) as a function of pump strength *ρ* (mM/s) in the model without ATP dynamics, with (1*/γ* = 25, green lines) and without (1*/γ* = 0, blue lines) the pump current term *I*_pump_*/γ* in Eq. (1). Including the pump current narrows the range of *ρ* over which SLEs occur and increases SLE duration. In both cases, the inter-SLE intervals increase with *ρ*. Within the common range of *ρ* in which SLEs occur, they increase more steeply with the pump current term, so that the two curves diverge progressively as *ρ* increases.

The NKA is electrogenic in its own right: by extruding three Na^+^ ions for every two K^+^ ions imported per cycle, the pump generates a net outward current that directly hyperpolarizes the membrane. This formulation has been adopted in a number of conductance-based neuron models [16, 26, 27, 52].

An event duration of 0 s indicates the absence of SLEs, which occurs in two distinct regimes. For low *ρ*, the NKA is too weak to restore ionic gradients, and the model becomes trapped in a depolarized state with a persistently high membrane potential (not shown).For high *ρ*, the pump instead compensates continuously ion fluctuations, maintaining the model in the baseline state and preventing SLE onset altogether. The range of *ρ* over which SLEs are observed depends on whether the pump current term is included in the voltage equation.

In its absence (1*/γ* = 0), recurrent SLEs occur over a broad range of *ρ* (approximately 0.25 to 2.4 mM/s). Within this range, interseizure duration increases monotonically with *ρ*, from approximately 23 s near the lower boundary to about 71 s near the upper boundary, while seizure duration peaks at about 20 s near the lower boundary before rapidly decreasing to a plateau of roughly 5 s that is maintained over most of the range, then dropping to zero beyond *ρ ≈* 2.4.

When the pump current term is included (1*/γ* = 25), the model instead displays two sharp transitions bounding a narrower range of *ρ* (approximately 0.8 to 2.0 mM/s) over which recurrent SLEs occur. Within this intermediate regime, SLEs are markedly longer than in the absence of the pump current term, peaking at nearly 155 s, and then decreases progressively to about 20 s as *ρ* approaches the upper transition boundary. Interseizure duration follows a trend similar to that observed without the pump current term, increasing smoothly from about 26 s to a peak of about 73 s near the upper transition boundary.

Overall, these results show that including the electrogenic pump current narrows the range of *ρ* over which SLEs occur, raising the pump activity required to escape the depolarized state at low *ρ* while lowering the pump activity sufficient to suppress SLEs at high *ρ*. Within this narrower seizure-permissive range, SLEs are also longer than without pump current, particularly near the lower boundary.

### Hodgkin-Huxley model

To show that the firing rate function and the potassium and sodium fluxes associated with neuronal firing shown in Fig. 1 can emerge from a more detailed biophysical model, we compared the extended Epileptor-2 with the classical Hodgkin–Huxley (HH) model [35]. In the HH model, the membrane potential *V* evolves according to the net current across the membrane, consisting of an external input current *I*_ext_ and three ionic currents (sodium, potassium, and leak):

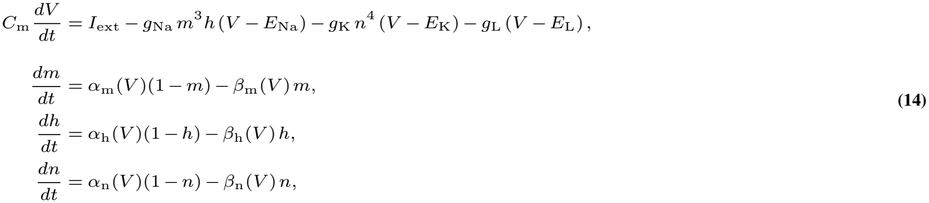

where *m, h*, and *n* are gating variables governing, respectively, the activation and inactivation of the sodium channel and the activation of the potassium channel. Each gating variable obeys first-order kinetics, driven by voltage-dependent opening and closing rates *α*_*x*_(*V*) and *β*_*x*_(*V*) (*x ∈ {m, h, n}*), which together set the open-state probability of each channel type and thereby modulate the effective conductances. These rate functions take the standard forms:

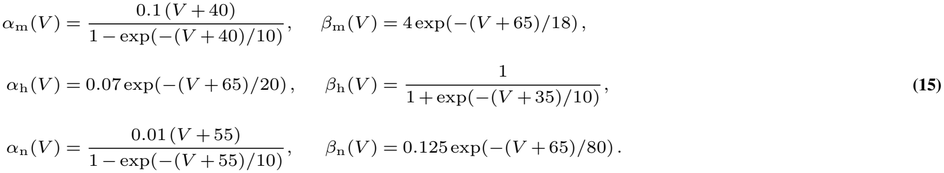

### ATP production parameter variation

In Fig. 8, we investigate the effects of impaired ATP production through the two parameters used to calibrate the model against the experimental data, namely *ATP*_prod,max_ and *K*_prod_. In Fig. 8.A-C, the parameter *ATP*_prod,max_ is varied over a range of values both above and below its calibrated value. When *ATP*_prod,max_ is increased, SLEs continue to occur for all tested values of *ATP*_prod,max_. In contrast, decreasing *ATP*_prod,max_ drives the model into SLEs lasting longer than 300s [42], i.e., SELE, accompanied by a strong decrease in ATP concentration. Concurrently, the extracellular potassium concentration remains between 8 and 15 mM during the SELEs. Finally, for very low values of *ATP*_prod,max_, ATP is fully depleted and the model remains in a persistent SELE state, sustained by ATP-independent potassium clearance.

**Fig. 8.**
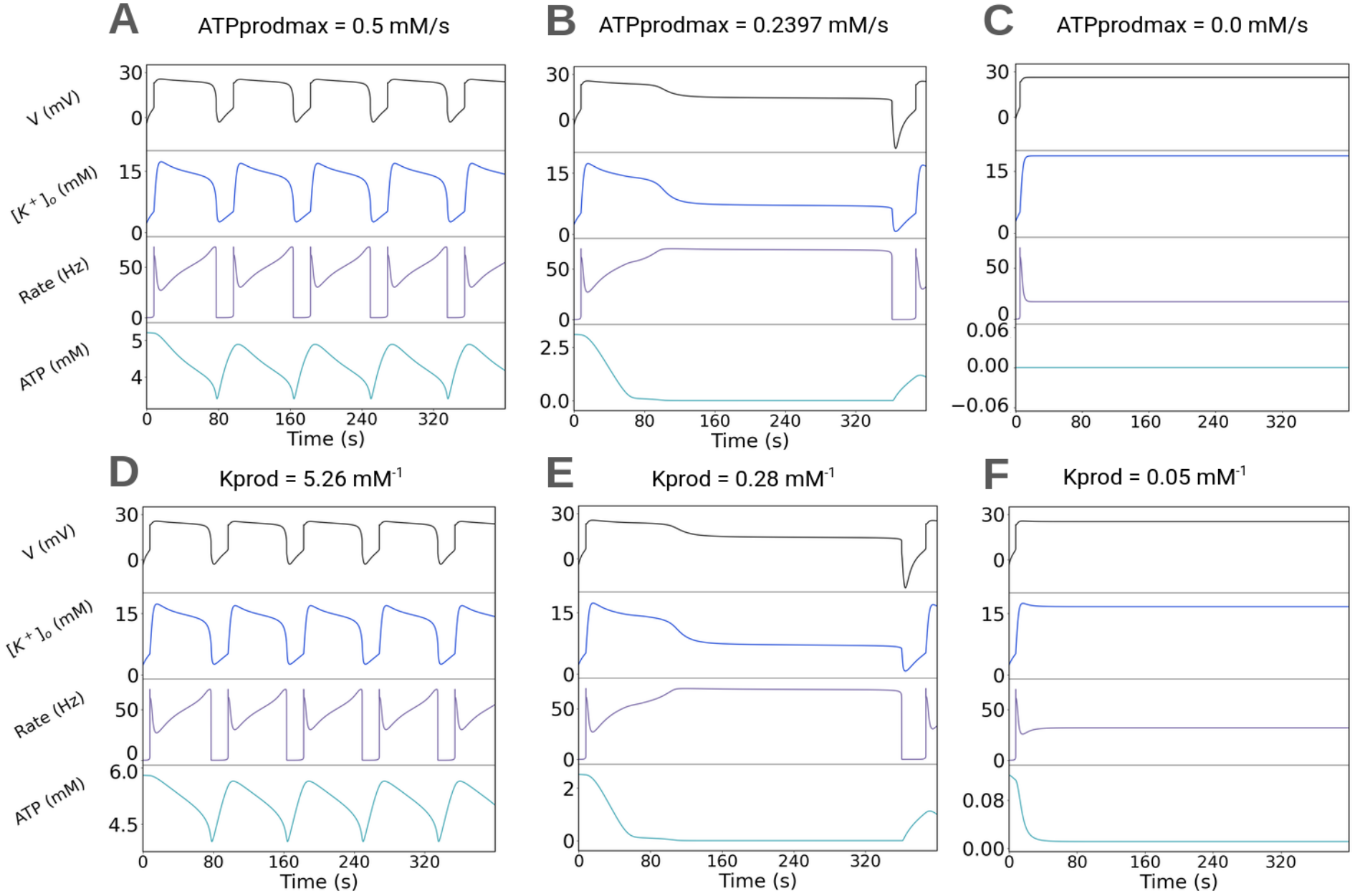
State transitions driven by varying (A-C) *ATP*_prod,max_ and (D-F) *K*_prod_ with *K*_bath_ = 10 mM. Parameter values are indicated above each panel. Note that the y-axis of the ATP time series is adjusted for each panel to make the small ATP fluctuations visible.

In Fig. 8D–F, varying the parameter *K*_prod_ produces similar behavior. For high values of *K*_prod_, ATP production is rapid but does not suppress SLEs. As *K*_prod_ decreases, ATP production slows down, leading to SELEs. Finally, for low values of *K*_prod_, the system becomes directly trapped in a persistent SELE.

### The role of oxygen in emergence of epileptiform activity

Another possible approach to studying metabolism in epilepsy is modeling oxygen as the limiting metabolic resource. In a study by Wei et al. [27], they investigated the influence of oxygen on the dynamics of a single-neuron model. In this model, oxygen directly influences neuronal and astrocytic NKA activity, as well as glial potassium reuptake. The aim of this section is to compare the results of Wei et al. [27] with those obtained using the extended Epileptor-2 model plugged with their oxygen-dependent equations. This comparison will show whether the dynamical transitions in our model depend on choosing ATP as the energetic variable or reflect the coupling between energy supply and pump activity more generally. It will also show whether reducing ATP production in our model captures the effects of limited oxygen supply.

The tissue oxygen concentration [*O*_2_]_*o*_ evolves according to a balance between consumption by the ionic pump and replenishment from the oxygen bath (representing diffusion from vasculature):

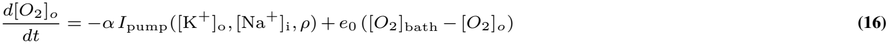

where *α* = 5.3g/mol scales the amount of oxygen consumed per unit of NKA current, and e_0_ = 0.17 s^*−*1^ is the rate constant governing passive oxygen diffusion from the bath (vasculature) into the tissue. [*O*_2_]_bath_ corresponds to the oxygen present in the medium surrounding the tissue; in this section, we will vary this parameter to observe its effect on epileptiform activity, following the approach used in the previously mentioned study [27].

The maximal rate of NKA, *ρ*, scales with the instantaneous oxygen availability, reflecting the fact that pump activity is an ATP-dependent and therefore oxygen-dependent process.

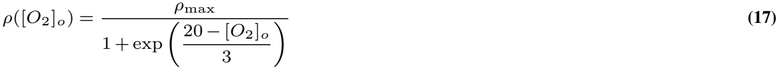

As [*O*_2_]_*o*_ decreases (hypoxia), *ρ* becomes very small (about 0.1% of *ρ*_max_ at [O_2_] = 0), impairing the pump’s ability to extrude Na^+^ and reuptake K^+^; as [*O*_2_]_*o*_ increases, *ρ* saturates at *ρ*_max_.

The glial potassium uptake strength, *G*_glia_, likewise depends on the oxygen level:

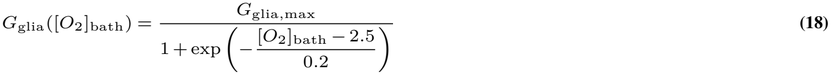

This makes glial clearance of extracellular potassium sensitive to the metabolic state of the tissue: under low bath oxygen, glial buffering capacity is reduced, further favoring potassium accumulation. To obtain the results below, we set *G*_glia,max_ = 15mM/s. Note that in the original study [27], *G*_glia,max_ was set to 5 mM*/*s. With this value, glial clearance was too weak to keep extracellular potassium in check over the range of bath oxygen levels we explored, and the model only produced SLEs or SDLEs. We therefore increased *G*_glia,max_ to 15 mM*/*s.

Note that extended Epileptor-2 model does not contain astrocytic NKA activity, so we removed this dependency from the d*O*_2_*/*dt equation.

To compare our oxygen-dependent model with that of Wei et al, we created a sketch (Fig. SM3A) of Fig. 3A of their study [27]. This representation illustrates the different transitions between the various epileptiform states.

Before comparing the two dynamical maps, we highlight the major differences between our state classifications. In the Wei et al. model, five states are possible: steady state (SS), which corresponds to the stable resting state; tonic firing (TF), in which the neuron fires continuously, occupying the parameter region between the SLE and SDLE regimes, seizures corresponding to our SLE, spreading depression corresponding to our SDLE and wave of death (WoD) state in which the membrane potential converges to Donnan equilibrium. Because our extended Epileptor-2 model describes population activity in terms of firing rates and does not produce a sustained elevated firing rate, it does not exhibit TF as defined by Wei et al. Moreover, our model does not exhibit a WoD state, whereas the model of Wei et al. does not exhibit an SELE state.

In Fig. 9.A, as [*O*_2_]_bath_ approaches zero, the model enters the wave-of-death (WoD) regime regardless of *K*_bath_. This regime corresponds to a persistent depolarization caused by severe oxygen deprivation. This thin but continuous band along the horizontal axis illustrates the critical role of oxygen: below a threshold oxygen level, the pump can no longer maintain the ionic gradients required to sustain physiological activity. Above this critical threshold, for low to moderate values of *K*_bath_, the system remains in a stable steady state (SS), reflecting preserved ionic homeostasis when oxygen supply is sufficient and potassium load is limited. The richest dynamics appears for intermediate values of *K*_bath_ combined with high [O_2_]_bath_: within this narrow window, the model exhibits both SLE and TF dynamics, which occupy two small, adjacent regions of the parameter space.

**Fig. 9.**
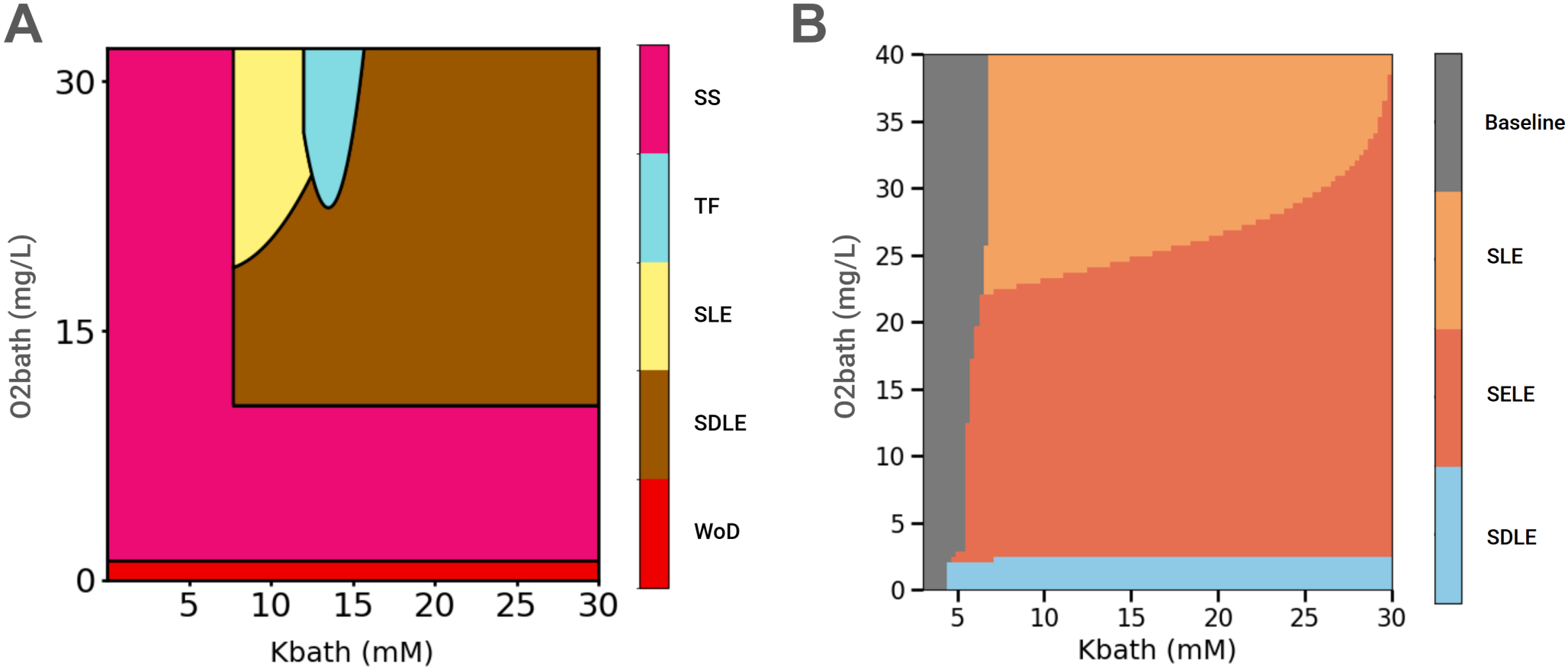
Comparison of the results obtained for a single neuron model [27] and a mass model (extended Epileptor-2), both oxygen-dependent. (A) Schematic illustration of the model dynamics for the parameters [*O*_2_]_bath_ and *K*_bath_, as presented in Fig. 3A of Wei et al. [27], adapted under CC BY-NC-SA 3.0. This heatmap describes the possible dynamics of the model: steady state (SS), tonic firing (TF) seizure-like event (SLE), Spreading Depression-like event (SDLE), wave of death (WoD). (B) Heatmap of the model dynamics with respect to [*O*_2_]_bath_ and *K*_bath_. The heatmap describes the possible dynamics of the model: baseline, seizure-like event (SLE), Status Epilepticus-like event (SELE), or Spreading Depression-like event (SDLE).

The presence of TF between the SLE and SDLE regions suggests a progressive transition in neuronal excitability as *K*_bath_ increases, before the system shifts toward a spreading-depression-like dynamic. Finally, the largest portion of the diagram, for *K*_bath_ above ~7 mM and [*O*_2_]_bath_ between 2 and 10 mg/L, is occupied by the SDLE (Spreading Depression-Like Event) regime, indicating that extracellular potassium accumulation alone, even under otherwise sufficient oxygen supply, is enough to trigger spreading depression events once a certain *K*_bath_ threshold is exceeded.

In our model (Fig. 9.B), for very low values of *K*_bath_ (below ~5 mM), the system remains at baseline regardless of [*O*_2_]_bath_: this vertical gray band on the left of the diagram indicates that, in the absence of a sufficient potassium load, oxygen deprivation alone is not enough to trigger pathological dynamics. Once *K*_bath_ exceeds this threshold, the system’s behavior becomes strongly dependent on [*O*_2_]_bath_. For low oxygen levels (*<* 2–3 mg/L), a thin band of SDLE appears along the lower boundary of the map. It is placed roughly at the location of a WoD regime observed in panel A. Hence, in both models, insufficient oxygenation leads to depolarized states, but in our model they take the form of SDLEs rather than WoD. In the model of Wei et al., the WoD corresponds to convergence of the membrane potential toward the Donnan equilibrium, at which the Nernst potentials of all permeant ions equal the membrane potential [53]. Because our membrane potential equation does not include Nernst potentials, the Donnan equilibrium cannot be represented, and a WoD-like state is indistinguishable from an SDLE.

The largest part of the diagram, for intermediate values of [*O*_2_]_bath_ (roughly between 3 and 20–25 mg/L depending on *K*_bath_), is occupied by the SELE regime, reflecting sustained, recurrent paroxysmal activity. This suggests that our population model is particularly prone to status-epilepticus-like states once a sufficient *K*_bath_ load disrupts ionic homeostasis.

The SLE regime (recurrent seizures shorter than 300 s), in turn, appears only for high values of [*O*_2_]_bath_ (above ~25–30 mg/L), and the boundary between SELE and SLE regions progressively shifts toward higher [*O*_2_]_bath_ values as *K*_bath_ increases. This curved boundary shows that, as the bath potassium load increases, a greater oxygen supply is required to keep events within SLE durations instead of SELE, illustrating a partial compensatory effect of oxygen against excess potassium.

Despite these differences, both models display a qualitatively similar sequence of transitions as a function of *K*_bath_ and [O_2_]_bath_. Some of the discrepancies between the two maps arise from the classification protocols themselves. In Wei et al. (Fig. 9A), the SS label covers every stable steady state, whether at rest or at a depolarized membrane potential. In our protocol, by contrast, only the resting state is labeled baseline, and a stable depolarized state is classified as SELE when the firing rate remains elevated, or as SDLE when it is close enough to 0.

In our classification, a state is labeled an SELE if the model converges to a high membrane potential state with a non-zero firing rate, or if oscillatory activity persists beyond 300 s. Because Wei et al, do not take event duration into account, their classification contains no SELE state. Furthermore, any stationary state with zero firing rate is classified as an SDLE, including a state in which NKA no longer functions due to a lack of metabolic resources, leading to pathological accumulation of potassium in the extracellular domain. This explains why, in the map of our model, the SDLE regime occupies the position of the WoD region in Fig. 9.A.

Finally, the quantitative differences in the extent of the regions arise from both the parameterization of the models and from their intrinsic nature: the extended Epileptor-2 is a neural mass model operating at the population level, whereas the model proposed by Wei et al. is a biophysical single-neuron model. These two modeling frameworks are therefore expected to produce different quantitative regime boundaries, even when governed by analogous equations of oxygen dependence of the pump.

### Firing rate variation effect on model dynamic

In this section, we aim to show that the model’s dynamics can differ from those presented in Fig. 5. There, we established that studying *ATP*_prod,max_ and *K*_prod_ led to qualitatively similar results. Here, we instead focus solely on heatmaps of *G*_glia_ and *ATP*_prod,max_, while varying two additional parameters, *V*_th_ and *V*_db_. Note that in Fig. 5, *V*_th_ = 10 mV and *V*_db_ = 25 mV; throughout this section, this configuration is considered as the control condition.

In Fig. 10.A, where *V*_th_ = 13 mV and *V*_db_ = 23 mV, the gap between the two thresholds is reduced, thereby lowering the maximum of the firing rate function. Compared to the control condition, the same dynamical states are observed, but over a much narrower range of *G*_glia_ (between 0 and 20 mM/s): the baseline state can be reached for smaller values of *G*_glia_, since less potassium buffering is required to compensate potassium accumulation. This follows from the increase in *V*_th_, which raises the threshold of the potassium-activation function and thus reduces potassium accumulation. Conversely, for smaller values of *G*_glia_, the domain corresponding to SELEs becomes substantially larger, indicating that *G*_glia_ struggles more to compensate potassium accumulation in this regime. This arises from the reduced gap between *V*_th_ and *V*_db_, which allows the model’s dynamics to more easily cross the firing rate function and transition from baseline directly to SELEs. In summary, increasing *V*_th_ enlarges the baseline region, since the threshold becomes harder to reach, but once this threshold is crossed, the model transitions more readily from baseline to SELEs due to the narrowed range of the firing rate function.

**Fig. 10.**
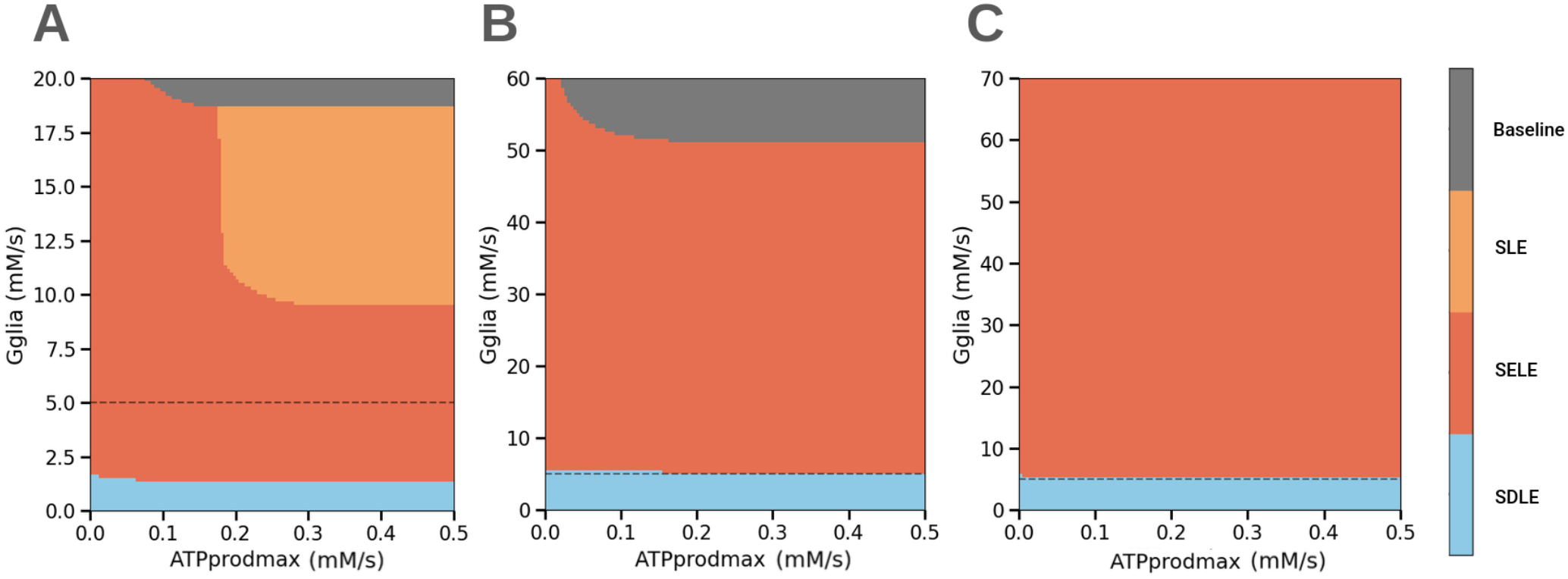
Heatmaps of model dynamics as a function of *{G*_glia_,*ATP*_prod,max_*}*. The heatmaps parameter combinations are: (A) *V*_th_ = 13 mV, *V*_db_ = 23 mV, (B) *V*_th_ = 10 mV, *V*_db_ = 5 mV, and (C) *V*_th_ = *−*5 mV, *V*_db_ = 5 mV. The heatmaps describe the possible dynamics of the model: baseline, seizure-like event (SLE), Status Epilepticus-like event (SELE), or Spreading Depression-like event (SDLE). Horizontal black dashed lines indicate the parameters chosen for Fig. 3. Note that the y-axis is adjusted for each panel in order to show that *G*_glia_ can not always compensate the SELEs. For these figures, *K*_bath_ is set to 10 mM; and, *K*_prod_ = 0.526mM^*−*1^.

In Fig. 10.B and C, we show that substantially reducing both *V*_th_ and *V*_db_, along with their separation, requires larger values of *G*_glia_ to compensate extracellular potassium accumulation. Moreover, because the gap between the two thresholds is smaller, the model predominantly exhibits SELEs and SDLEs whenever it departs from the baseline state. Overall, these results demonstrate that the excitability of the neuronal population is also a key determinant of the system’s dynamics.

